# SpaGMD: spatial generalized matrix decomposition denoising improves the reliability of spatially variable gene detection and spatial co-expression module identification

**DOI:** 10.64898/2026.12.16.774667

**Authors:** Jinal Shah, Yue Wang

## Abstract

Spatially variable gene (SVG) detection methods often disagree. We hypothesize that spatially correlated noise is a major cause. Denoising, common in other analyses, rarely targets SVG detection. We propose SpaGMD, a spatial generalized matrix decomposition that denoises expression upstream of any SVG method, so practitioners keep their preferred method. SpaGMD models expression as low-rank shared programs, such as spatial co-expression modules, plus spatially correlated noise. By denoising each spot from its own profile, SpaGMD reduced false-positive SVGs for four methods in simulations and improved cross-method agreement and module detection in real data.

## 1 Introduction

Spatially resolved transcriptomics (SRT) has emerged as one of the fastest-evolving fields in genomics, recognized as “Method of the Year” by Nature Methods in 2020 [1]. It has transformed our ability to study gene expression in its native tissue context, enabling simultaneous measurement of transcriptome-wide activity and spatial coordinates across thousands of locations. This technological leap has revealed how cellular identity, tissue architecture, and disease microenvironments are spatially organized in ways that bulk and single-cell sequencing cannot capture. Imaging based SRT technologies such as seqFISH [2–4], MERFISH [5], and 10x Xenium [6] allow single-cell or even subceullar level resolution, but have lower throughput and therefore do not have transcriptome-wide gene expression measurement. In contrast, sequencing-based platforms such as Spatial Transcriptomics [7], 10x Visium [8], and Slide-seq [9, 10] profile the whole transcriptome, but with shallow coverage at each location, so the resulting expression matrices are sparse and noisy [11].

A central analytical task in this field is the identification of spatially variable genes (SVGs), defined as genes whose expression varies systematically across tissue space. SVG detection is typically one of the first analyses performed after quality control and normalization, and its output is used throughout the rest of the analysis: SVGs form the foundation for downstream analyses including spatial clustering, tissue domain identification, trajectory inference, and multi-modal integration. SVGs are also biological findings in their own right; for example, a recent cross-tissue SVG atlas identified spatial gene programs associated with metastasis and immune infiltration in cancer [12]. Errors in SVG detection therefore propagate both to downstream analyses and to biological conclusions.

The rapid growth of the field has been matched by an equally rapid proliferation of computational methods for SVG detection. A recent review categorized 34 such methods [13], spanning Bayesian models, regression-based approaches, random-effects models, and dependence tests under Gaussian, Poisson, and negative binomial assumptions (e.g., [14–19]). The same review showed that these methods target conceptually different notions of spatial variability, namely *overall, cell-type-specific*, and *spatial-domain-marker* SVGs, so some disagreement between categories is expected by design.

While the diversity of SVG detection methods reflects the field’s rapid growth, it also creates a practical challenge: even methods that target the same category of SVGs frequently disagree on which genes are spatially variable [20, 21]. In a systematic evaluation of eight SVG detection methods across 22 real spatial transcriptomics datasets and 9 simulated datasets, Chen et al. (2024) found moderate-to-high concordance in gene rankings for several methods, with average pairwise Spearman correlations exceeding 0.8 within two groups of methods (Giotto k-means/Giotto rank and MERINGUE/Moran’s I/nnSVG). Despite this concordance in ranking, the numbers and identities of genes declared significant at an adjusted *p*-value threshold of 0.05 differed substantially across methods. In many datasets, the number of SVGs shared by all eight methods was close to zero, while individual methods identified many unique SVGs. These findings highlight that agreement in gene rankings does not necessarily translate into agreement in significant SVG assignments, raising concerns about the reliability and comparability of statistical significance estimates across methods. Their simulation results further showed that, for several methods, nominal FDR thresholds did not adequately reflect the observed false discovery rates, underscoring the challenges of reliable SVG detection in noisy spatial transcriptomics data. A more recent large-scale benchmarking study of 20 SVG detection methods across 662 datasets [12] found that while several methods showed strong agreement with pathologist-annotated marker genes in well-organized tissues such as brain and thymus, reproducibility declined substantially in structurally heterogeneous tissues such as lung and cervix, and agreement between methods was consistently higher within studies than across studies. This suggests that discrepancies arise not only from differing statistical assumptions but also from differences in each method’s sensitivity to the biological and technical heterogeneity inherent to ST data, and that characteristics of the data themselves are a major driver of instability.

Unlike differential expression in bulk RNA-seq, where ground truth can be approximated through experimental validation or spike-ins, spatial variability is difficult to verify independently; there is no gold standard gene list to benchmark against in most tissues. When methods built on different statistical assumptions identify different SVG sets, a researcher, particularly one with limited quantitative training, faces an under-determined problem: should they take the union, the intersection, or the output of a single method? The union accumulates the false positives of every method, the intersection sacrifices power, and relying on a single method ties the conclusions to that method’s assumptions. Each choice carries different downstream consequences for spatial clustering, domain identification, and biological interpretation.

We hypothesize that a major contributor to this disagreement is the challenging nature of spatial transcriptomics data, and in particular its spatially structured noise. Gene expression matrices are typically sparse, high-dimensional, and characterized by a low signal-to-noise ratio, making biologically meaningful spatial patterns difficult to distinguish from technical variation. Importantly, technical variation can itself be spatially correlated. In array-based platforms, for example, transcripts can diffuse into neighboring spots (“spot swapping”) [22], and the additional experimental steps required to preserve spatial location introduce further technical noise [23]. Recent studies have also documented spatially localized technical artifacts, including tissue-edge effects, capture-area border effects, and regions of systematically reduced sequencing depth across spatial transcriptomics slides [24, 25]. Such artifacts can introduce spatial patterns in measured expression that do not necessarily reflect underlying biological variation. Spatially correlated noise is particularly harmful for SVG detection. Noise that is independent across locations mainly reduces power, but noise that is correlated across neighboring locations creates exactly the spatial autocorrelation that SVG tests are designed to detect, and can therefore cause genes without true spatial variation to be declared spatially variable. Because SVG detection methods model spatial dependence differently, through kernel-based covariance tests, Gaussian-process random effects, or graph-based autocorrelation statistics, each method may respond differently to the same noise or artifacts. The result is a set of method-specific false positives, possibly concentrated near the significance threshold. In such settings, performing statistical inference directly on the observed expression matrix (even after normalization and transformation) may lead to unstable inference. If this hypothesis holds, appropriately denoising the expression data before testing should reduce false discoveries for existing SVG methods and, as a consequence, improve their agreement. Practitioners would then obtain more reliable SVG lists regardless of which method they use, the choice among union, intersection, or a single method would become less consequential, and downstream analyses built on these lists would inherit fewer spurious genes.

To this end, we introduce the spatial generalized matrix decomposition (SpaGMD), a fast denoising method for SRT data. SpaGMD models the normalized expression matrix as the sum of a low-rank signal and a noise matrix that follows a matrix-variate normal distribution, with spatial covariance among locations and independence across genes. The low-rank assumption encodes the expectation that expression is organized into a relatively small number of shared programs, such as spatial expression patterns and clusters of co-regulated genes, together with shared variation that is not spatially organized. This structure is also what allows the signal to be separated from spatially correlated noise: both may vary smoothly across the tissue, but the signal is shared by many genes, whereas the noise is gene-specific. Building on the generalized least-squares matrix decomposition (GMD) [26], SpaGMD estimates the signal by weighting the reconstruction error with the inverse of the spatial noise covariance. The estimate requires only a single Cholesky factorization and one singular value decomposition (SVD), and the rank is selected adaptively from the data. The resulting low-rank estimate, which has the same dimension as the observed data, serves as the denoised expression matrix.

The denoised matrix can then be supplied, without modification, to existing SVG detection methods that operate on normalized expression. Our goal is therefore not to add another SVG test to an already rich literature, but to provide a method-agnostic denoising step that sits upstream of SVG detection. Practitioners can keep their preferred SVG pipeline and still benefit from improved input data.

SpaGMD differs from existing approaches in several ways. A number of denoising and imputation methods have been developed for SRT, including model-based correction of spot swapping [22], image- and position-informed denoising [23], region-specific imputation [27], and deep-learning approaches [28–30]. These methods were designed mainly to improve clustering, domain detection, or resolution, and many borrow information by aggregating expression across neighboring locations. Such neighborhood aggregation can introduce spatial autocorrelation into every gene, including genes without true spatial variation, which is precisely what SVG tests look for. SpaGMD does not average across neighboring locations. Instead, the denoised profile at each location is a projection of that location’s own observed profile onto a low-dimensional gene subspace; the spatial covariance enters only through how this subspace is estimated, by down-weighting spatially correlated noise. Without this spatial weighting, SpaGMD reduces to the standard PCA reconstruction, which ignores the spatial dependence of the noise. Spatially aware dimension-reduction methods such as SpatialPCA [11], GraphPCA [31], STAMP [32], and SpaHDmap [33] instead learn low-dimensional embeddings of locations for visualization, clustering, and domain detection, rather than a denoised gene-level expression matrix for gene-level inference. Most closely related, spMOCA [34] also adopts a spatially informed matrix-normal model, but its goal is to infer gene co-expression networks after accounting for spatial dependence, rather than to recover a denoised expression signal. Finally, SpaGMD extends a line of work on GMD for structured high-dimensional data [26, 35, 36] to spatial transcriptomics.

We focus on overall SVGs and evaluate SpaGMD as a preprocessing step for four representative methods that span distinct statistical frameworks: SPARK-X [16], nnSVG [18], HEARTSVG [19], and MERINGUE [17]. In simulations with known spatial patterns and spatially correlated noise, SpaGMD recovers the underlying expression signal more accurately than either the observed data or a PCA reconstruction, and it substantially reduces false-positive SVG calls for all four methods while retaining power when the rank is not underestimated. In a breast cancer dataset, SpaGMD yields smaller SVG lists and higher agreement among the four methods. Finally, because the low-rank signal encodes shared spatial programs, the denoised matrix also provides better input for existing procedures that group SVGs into spatial gene modules: applying the module-detection procedures of MERINGUE and Giotto [37] to SpaGMD-denoised expression improved recovery of the true modules in simulations, and produced more compact modules in a mouse olfactory bulb dataset.

## 2 Results

### 2.1 SpaGMD method overview

We developed SpaGMD, a method that denoises spatial transcriptomics data by removing spatially correlated noise from gene-expression profiles (Fig. 1A). SpaGMD models the normalized expression matrix as the sum of a low-rank signal and noise (see “Data model and assumptions” in Methods). The signal consists of a small number of expression programs shared across genes, such as spatial co-expression modules. The noise is correlated across neighboring locations, for example because transcripts diffuse into nearby spots, but is independent across genes. Our overarching goal is to make SVG detection and module identification more reliable by estimating this signal and supplying it, in place of the observed expression, to existing methods.

**Fig. 1.**
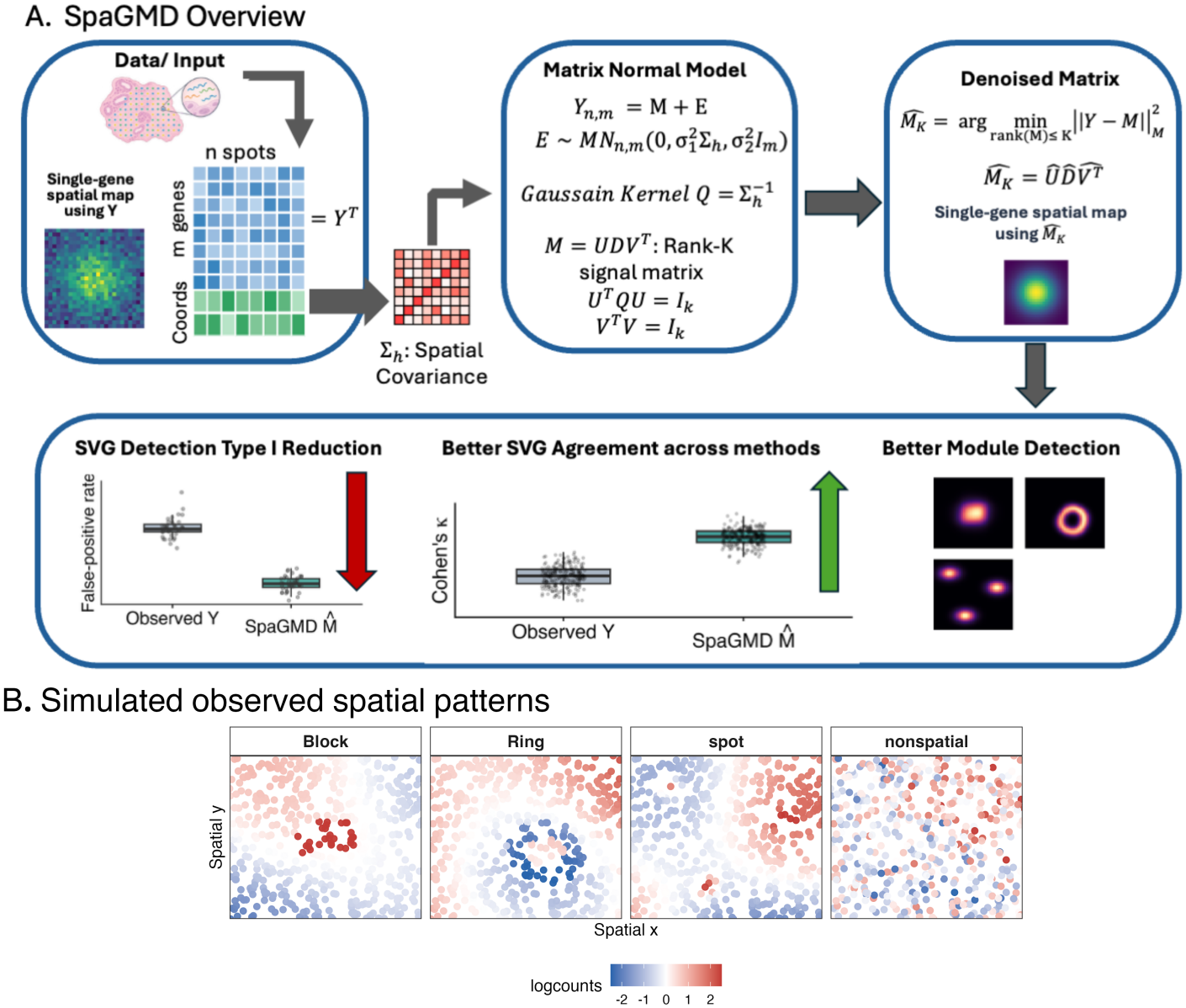
Overview of SpaGMD and simulated spatial expression patterns. **(A)** Schematic of the proposed spatially informed generalized matrix decomposition (SpaGMD) framework. The method takes a normalized gene-expression matrix and corresponding spatial coordinates as inputs. Spatial relationships among tissue locations are represented by a covariance kernel, whose inverse provides the spatial weighting matrix for generalized matrix decomposition. A low-rank expression matrix is reconstructed from the retained components and used in downstream analyses, including SVG detection and spatial gene-module identification. **(B)** Representative simulated spatial expression patterns, including block, ring, and hotspot patterns, together with a non-spatial expression pattern.

To estimate the signal, we adapt the generalized least-squares matrix decomposition (GMD) [26], which computes a low-rank approximation of a matrix under weights for its rows and columns. We model the spatial covariance of the noise with a Gaussian kernel of the distances between locations. The kernel bandwidth *h* determines the spatial range of the noise correlation, with smaller bandwidths emphasizing local relationships and larger bandwidths capturing broader spatial structure. The inverse of the resulting covariance matrix provides the location weight for GMD, while the gene weight is set to the identity, which treats the remaining noise as gene-specific and assigns all gene–gene co-expression to the signal. With these two weights, GMD gives the maximum likelihood estimate of the signal under our model (see “Estimation of the signal by SpaGMD” in Methods). Instead of the iterative power method used for general GMD, we compute this estimate in closed form (Algorithm 1). A Cholesky factor of the location weight whitens the spatially correlated noise, and a single singular value decomposition (SVD) of the whitened data gives the solution. Both computations are performed once for each bandwidth, and the estimates for all ranks follow from the same SVD, so SpaGMD is fast and can be evaluated over several ranks without refitting.

The decomposition yields spatial factors, singular values, and gene loadings. The leading components that explain a prespecified fraction of the total weighted variance are retained (see Methods), and these components are combined to reconstruct the denoised expression matrix. The denoised profile at each location is the projection of the observed profile at that same location onto a low-dimensional gene subspace (Proposition 1). Thus, unlike smoothing, which averages expression across neighboring locations and can create spurious spatial patterns, SpaGMD uses spatial information only to determine which gene directions carry signal.

Finally, because the denoised matrix has the same dimensions as the input, SpaGMD sits upstream of existing SVG detection and module identification methods, which are applied to it without modification. Practitioners can therefore keep their preferred method and its settings, adding only a fast preprocessing step. We assess this framework using simulations with known spatial expression patterns and spatially correlated noise, followed by applications to real spatial transcriptomics datasets to investigate its effects on SVG detection and spatial gene-module identification.

### 2.2 SpaGMD recovers the signal and reduces false-positive SVGs while preserving power

Each simulated expression matrix consisted of three components (see “Simulation design” in Methods): a spatially structured signal carried by the SVGs, a non-spatial low-rank signal carried by the non-SVGs, and spatially correlated noise in every gene. The SVGs followed three distinct expression patterns, block, ring, and hotspot, representing different forms of spatial heterogeneity (Fig. 1B). The SVGs that share a pattern form a spatial co-expression module, and these modules serve as the ground truth for module identification in the next section. This design allowed us to assess two kinds of separation: whether SpaGMD separates the signal from the spatially correlated noise, and whether the denoised data separate SVGs from non-SVGs more reliably.

We first considered a baseline setting with 500 spatial locations and 150 genes, of which 60% were designated as true SVGs. Specifically, among the 90 SVGs, 40 followed the block pattern, 40 the ring pattern, and 10 the hotspot pattern. We evaluated three aspects of performance. Signal recovery, which reflects the separation of signal from noise, was measured by the relative Frobenius error between the reconstructed and true signal matrices. The separation of SVGs from non-SVGs was measured by the empirical type-I error, the proportion of non-SVGs declared SVGs, and by the power, the proportion of true SVGs declared SVGs. We compared SpaGMD with the observed expression matrix (raw *Y*) and the reconstruction from principal component analysis (PCA), which uses the same low-rank structure but ignores the spatial correlation of the noise, using the true underlying rank for both decompositions and the true spatial bandwidth for SpaGMD. Type-I error and power were evaluated for four widely used SVG detection methods: HEARTSVG, MERINGUE, nnSVG, and SPARK-X (Fig.2 A–C).

**Fig. 2.**
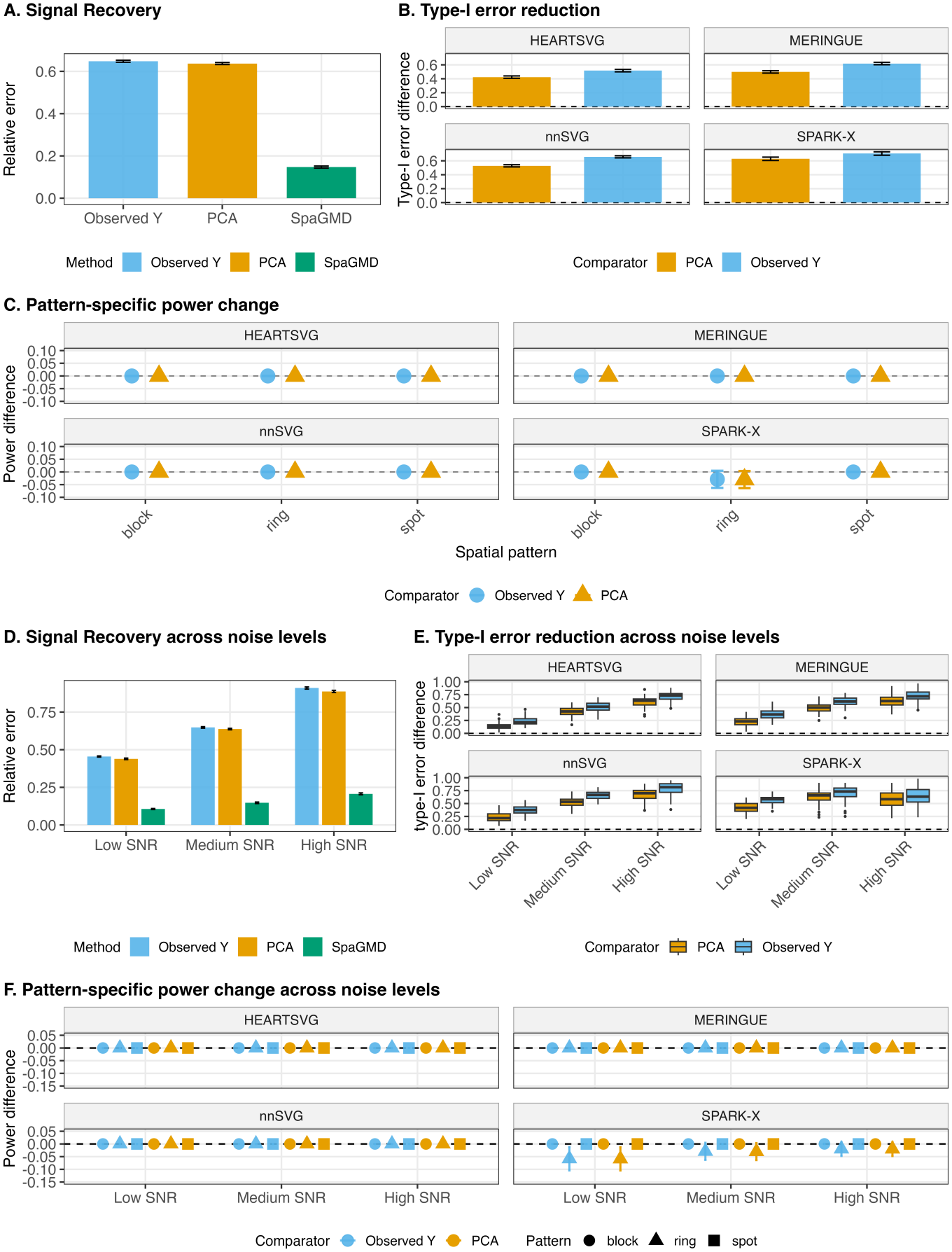
Mean-matrix recovery and SVG detection performance of SpaGMD under the baseline simulation and varying residual noise levels. All SpaGMD reconstructions use the true spatial bandwidth and true rank. **(A)** Relative Frobenius reconstruction error for raw *Y*, PCA, and SpaGMD. **(B)** Type-I error reduction for SpaGMD relative to PCA and raw *Y* across four SVG detection methods. **(C)** Pattern-specific SVG detection power differences. **(D-F)** Corresponding results across low, medium, and high residual-noise levels (*a* = 0.25, 0.50, and 1.00, respectively). The corresponding realized spatial (*M*_1_*/E*) and non-spatial (*M*_2_*/E*) signal-to-noise ratios were 1.22/3.64, 0.60/1.79, and 0.30/0.91, respectively. Bars and points with error bars show means and approximate 95% confidence intervals; boxplots show replicate-level distributions.

By incorporating spatial covariance information, SpaGMD substantially improved recovery of the underlying signal compared with both raw *Y* and PCA (Fig.2A). The relative Frobenius reconstruction error was 0.15 for SpaGMD, compared with 0.65 for raw *Y* and 0.64 for PCA. We next examined whether this improved signal recovery affected downstream SVG detection. Across all four detection methods, SpaGMD consistently reduced empirical type-I error relative to both PCA and raw *Y* (Fig. 2B). The reduction was particularly strong for SPARK-X (0.63 and 0.70 for PCA and raw *Y*, respectively) and nnSVG (0.53 and 0.66 for PCA and raw *Y*, respectively), although the magnitude varied among methods. The narrow confidence intervals across simulation replicates indicate low Monte Carlo variability, suggesting that the observed reductions in type-I error were consistent across replicates. Importantly, the reduction in type-I error was generally achieved with little change in SVG detection power (Fig. 2C). For HEARTSVG, MERINGUE, and nnSVG, the power differences between SpaGMD and the comparators were close to zero for all three patterns. The only noticeable change was a modest decrease in power for SPARK-X on the ring pattern (about 3 percentage points), which has the weakest signal of the three patterns, whereas block and hotspot detection was unchanged. Thus, under the baseline setting, the principal benefit of SpaGMD was improved signal recovery and reduced false-positive detection while maintaining similar sensitivity to true SVGs.

To examine how performance depends on the noise level, we varied the scale of the spatial noise covariance while holding the remaining simulation parameters fixed (Fig. 2D-F), which lowered both the spatial and non-spatial signal-to-noise ratios (SNRs). As the noise increased, the reconstruction error of raw *Y* and PCA rose steeply, from about 0.45 to 0.9, whereas that of SpaGMD rose only from 0.10 to 0.21 (Fig. 2D). Similarly, the reduction in empirical type-I error by SpaGMD generally grew as the noise increased (Fig. 2E). The relatively narrow boxplots across noise levels further indicate that these improvements were consistent across simulation replicates, despite some method-specific variation. Power was unchanged for HEARTSVG, MERINGUE, and nnSVG, and the modest loss for SPARK-X on the ring pattern became smaller at higher noise levels (Fig. 2F). Together, these findings indicate that, when the spatial covariance used by SpaGMD captures the structure of the noise, SpaGMD removes the noise effectively and its performance depends little on the noise level, whereas raw *Y* and PCA deteriorate as the noise increases. As a result, SpaGMD improves the specificity of SVG detection while largely preserving sensitivity, even under strong spatially correlated noise.

### 2.3 Effect of the rank on SVG detection and spatial gene-module recovery

The rank *K* is the key parameter of SpaGMD: the leading *K* components are kept as signal, and the remaining components are discarded as noise. Since the true rank is not known in real applications, we investigated the sensitivity of downstream performance to this choice. Specifically, we compared SpaGMD reconstructions using the true rank (*K* = 8), ranks selected to explain 80% or 95% of the cumulative weighted variance (median *K* = 4 and 5.5 across replicates, respectively), and an overestimated rank (*K* = 10), while fixing the spatial bandwidth at its true value (Fig. 3). Both variance thresholds therefore underestimated the rank, because the weakest signal components explain only a small share of the total weighted variance. We compared SpaGMD with raw *Y* only, the input that practitioners would otherwise analyze.

**Fig. 3.**
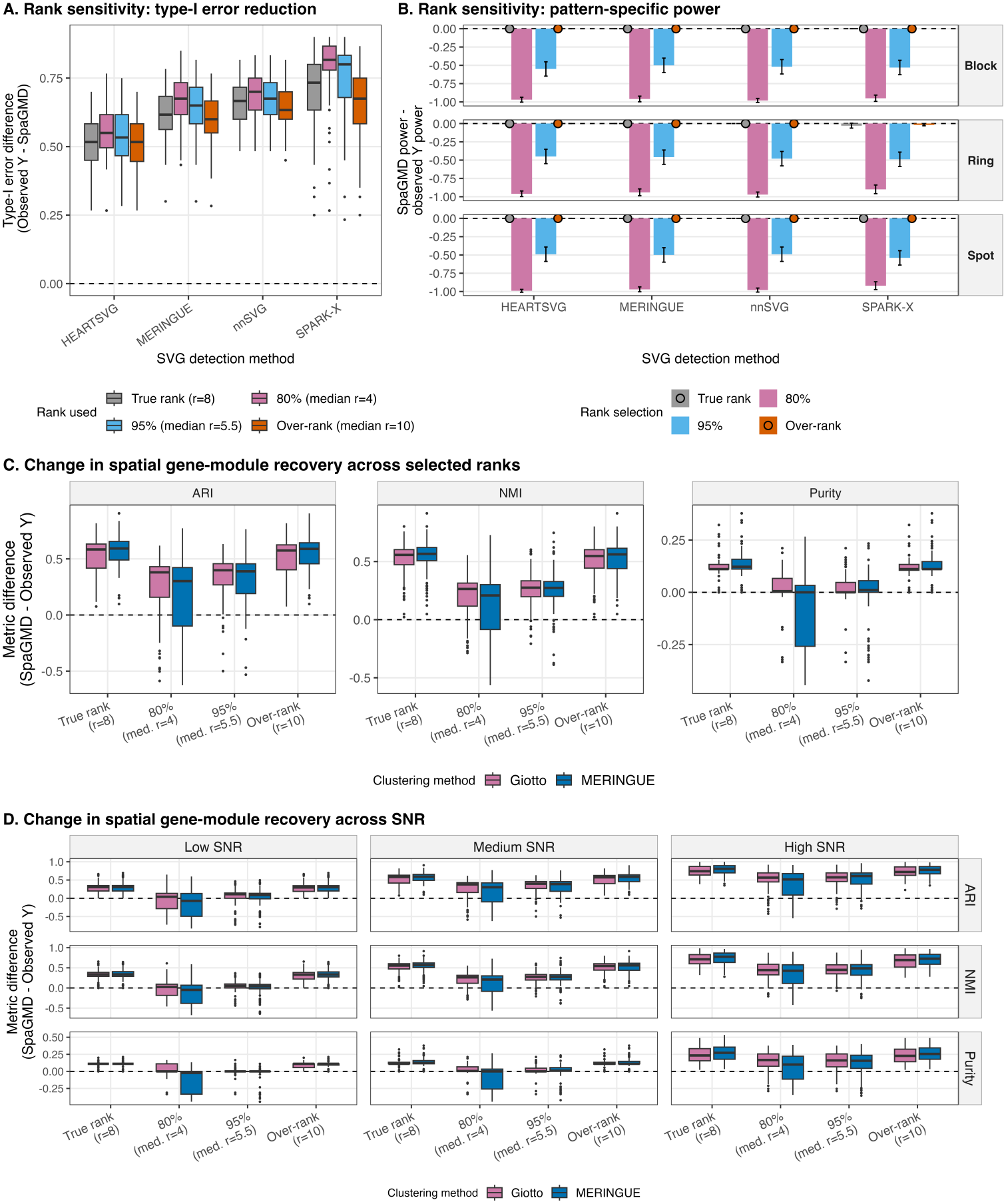
Sensitivity of SpaGMD to rank selection and residual noise. **(A)** Reduction in type-I error relative to observed *Y* across SVG detection methods and rank-selection strategies. **(B)** Differences in SVG detection power between SpaGMD and observed *Y* for block, ring, and spot expression patterns. **(C)** Changes in spatial gene-module recovery, measured by ARI, NMI, and purity, across rank-selection strategies using MERINGUE and Giotto. **(D)** Corresponding changes in spatial gene-module recovery across low, medium, and high SNRs. Rank-selection strategies include the true rank (*r* = 8), 80% and 95% cumulative variance thresholds (median ranks of 4 and 5.5, respectively), and over-estimated rank (*r* = 10). Differences are calculated as SpaGMD minus observed *Y*, except for type-I error in (A), which is calculated as observed *Y* minus SpaGMD. Thus, positive values indicate improved performance after SpaGMD reconstruction. Boxplots show replicate-level distributions; bars and points with error bars in (B) show means and approximate 95% confidence intervals. Dashed horizontal lines indicate no difference.

SpaGMD consistently reduced empirical type-I error relative to the observed expression matrix across all rank-selection strategies and SVG detection methods (Fig. 3A). In contrast, SVG detection power was considerably more sensitive to rank selection (Fig. 3B). When the true rank was used, SpaGMD preserved detection power across the three spatial patterns, consistent with the baseline results. Underestimating the rank, however, reduced power substantially. Selecting the rank explaining 80% of the cumulative weighted variance resulted in almost null power across all methods and patterns, and the 95% threshold reduced power by about half. With too few components, part of the SVG signal is discarded together with the noise, so many true SVGs are no longer detected. This loss of power also explains why the two thresholds gave slightly larger reductions in type-I error than the true rank: fewer genes of either kind were declared SVGs. Overestimating the rank, in contrast, preserved power but gave a slightly smaller reduction in type-I error than the true rank, most visibly for SPARK-X. The extra components capture part of the spatially correlated noise, which is then tested as spatial signal.

A common analysis after SVG detection is to group the SVGs into spatial co-expression modules, sets of genes with similar spatial patterns that often share biological functions. In our design, the 90 true SVGs form three modules defined by their block, ring, and hotspot patterns. We next evaluated whether SpaGMD improves the recovery of these modules and how this depends on the rank. Using the three patterns as ground-truth module labels, we compared clustering results obtained from the observed matrix *Y* and SpaGMD reconstructions using two existing spatially aware module detection methods, MERINGUE and Giotto, both applied to the 90 true SVGs so that module recovery is not affected by errors in SVG detection. Spatial gene-module recovery was evaluated using the adjusted Rand index (ARI), normalized mutual information (NMI), and cluster purity (see “Simulation design” in Methods). SpaGMD generally improved spatial gene-module recovery relative to the observed matrix across rank-selection strategies (Fig. 3C). With the true rank, SpaGMD improved all three metrics in nearly every replicate, with a median gain in ARI of about 0.6. Overestimating the rank gave almost the same gains, with slightly more variation across replicates. Unlike in SVG detection, the extra components did little harm here: an overestimated rank still retains all the components that distinguish the three modules, and the added noise was not strong enough to obscure them. Ranks selected using 80% or 95% cumulative variance thresholds also yielded improvements in ARI and NMI compared to *Y*, but the gains were smaller and more variable, purity was unchanged on average, and clustering was occasionally worse than with *Y*. With too few components, part of the information that separates the modules is discarded. Across noise levels (Fig. 3D), the gains in module recovery with the true or overestimated rank grew as the noise increased, consistent with Fig. 2D, whereas underestimated ranks gave little or no gain at the lowest noise level. Overall, these results highlight the importance of rank selection for downstream inference: while SpaGMD consistently reduced false-positive SVG detection, retaining too few components could compromise SVG detection power and spatial gene-module recovery, whereas retaining too many components slightly increased false positives.

In addition to the rank, we examined the sensitivity of SpaGMD to the spatial bandwidth, the numbers of spatial locations and genes, and the proportion of true SVGs (Additional file 1: Figs. S1, S2, and S3). In all settings, SpaGMD reduced empirical type-I error relative to the observed matrix with little change in power, and it generally improved module recovery. These results were similar for the true bandwidth and for the two data-driven bandwidths used in the real-data analyses below, the median and the 80th percentile of the pairwise distances between locations. The reduction in type-I error also grew with the number of spatial locations.

### 2.4 SpaGMD yields fewer and more concordant SVG calls across detection methods in human breast cancer

Next, we evaluated SpaGMD using a publicly available human breast cancer spatial transcriptomics dataset. After filtering genes with fewer than 100 total counts across spatial locations, 1,510 genes were retained across 251 spots. In the simulations, the true SVGs were known, so false positives and power could be measured directly. In real tissue the true SVGs are unknown, so we instead focused on the agreement among SVG detection methods. Agreement matters in practice because practitioners typically apply a single method, and their conclusions should not depend on which one they choose. It is also a direct test of our hypothesis: if spatially correlated noise causes method-specific false positives, removing it should make the methods agree more. We compared SVG detection using the observed normalized expression matrix (*Y*), the PCA reconstruction, and SpaGMD-reconstructed expression matrices, using the same four SVG detection methods as in the simulations. Ranks were selected by the 80%, 90%, and 95% cumulative variance thresholds, and SpaGMD used two data-driven bandwidths, the median and the 80th percentile of pairwise spatial distances (see “Real-data analysis workflow” in Methods). Agreement was quantified by Fleiss’ kappa, calculated from the binary SVG calls of the four methods (Fig. 4A-C).

**Fig. 4.**
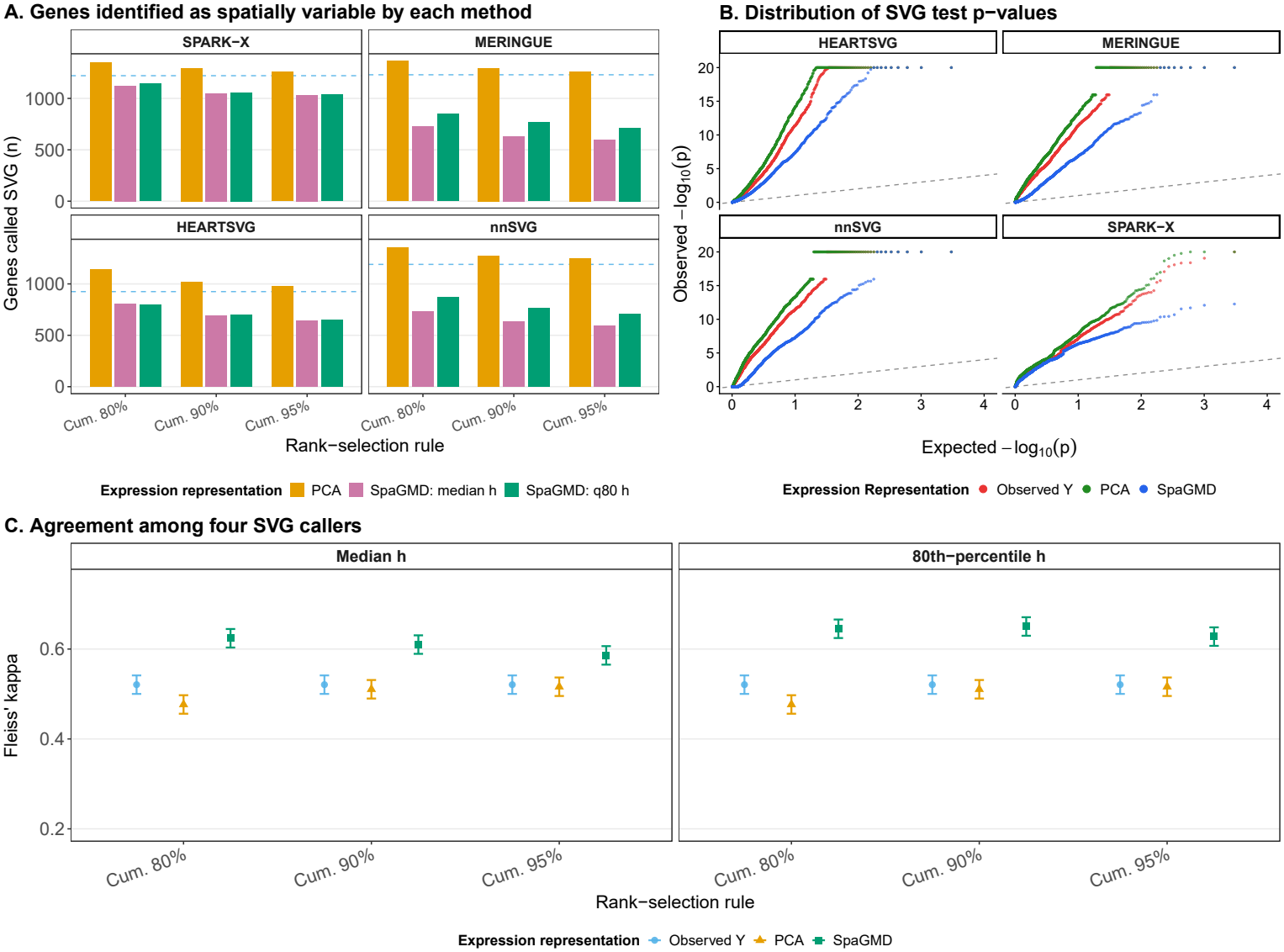
Effects of SpaGMD reconstruction on SVG detection and agreement among SVG detection methods in human breast cancer tissue. **(A)** Number of spatially variable genes (SVGs) identified by SPARK-X, MERINGUE, HEARTSVG, and nnSVG using the observed normalized expression matrix (*Y*), PCA, and SpaGMD reconstructions across cumulative variance thresholds of 80%, 90%, and 95%. SpaGMD was evaluated using both the median and 80th-percentile spatial bandwidths. Dashed horizontal lines indicate the SVG counts obtained from *Y* as a reference. **(B)** Quantile–quantile (Q-Q) plots comparing the observed distributions of raw SVG-test *p* values with the theoretical uniform-null expectation for *Y*, PCA, and SpaGMD. PCA and SpaGMD reconstructions correspond to the 90% cumulative variance threshold, with SpaGMD evaluated at the 80th-percentile bandwidth. The dashed diagonal lines represent the null expectation. Observed − log_10_(*p*) values were capped at 20 for visualization. **(C)** Agreement among the four SVG detection methods, quantified using Fleiss’ kappa, across expression representations, bandwidths, and rank-selection thresholds. Points indicate kappa estimates, and error bars represent 95% confidence intervals.

The number of genes identified as spatially variable varied substantially across SVG detection methods and expression representations (Fig. 4A). PCA consistently identified more SVGs than either SpaGMD or the observed normalized expression matrix across all four methods. In contrast, SpaGMD called fewer SVGs than *Y* for all four methods, at every rank-selection threshold and with both bandwidths; the reduction was largest for MERINGUE and nnSVG and smallest for SPARK-X. Thus, a low-rank reconstruction by itself does not reduce SVG calls: PCA, which uses the same low-rank structure but ignores the spatial correlation of the noise, increased them, whereas SpaGMD, which models that correlation, reduced them. PCA therefore serves as a benchmark that separates the effect of modeling spatially correlated noise from that of dimension reduction alone. For both decomposition methods, the number of detected SVGs tended to decrease slightly as the cumulative variance threshold increased. Within SpaGMD, the two bandwidth choices produced nearly identical SVG counts for SPARK-X and HEARTSVG. For MERINGUE and nnSVG, the 80th-percentile bandwidth generally yielded slightly more SVGs than the median-distance bandwidth.

To further examine these differences, we compared the distributions of the raw SVG-test *p*-values using quantile–quantile (Q-Q) plots (Fig. 4B). Across all four SVG detection methods, SpaGMD generally exhibited less extreme deviations from the theoretical uniform-null distribution than observed expression and PCA, while PCA showed the greatest deviations. These patterns are consistent with the smaller number of SVGs detected following SpaGMD reconstruction and suggest a more selective SVG detection profile. However, reduced extreme deviation of the *p*-value does not necessarily indicate improved statistical calibration or the removal of false positives, as true spatial signals may also be attenuated during reconstruction depending on rank selection. Thus, next, we assessed the agreement among the methods across the representations (Fig. 4C). SpaGMD consistently achieved higher agreement than both the observed normalized expression matrix and PCA across the evaluated rank-selection thresholds and bandwidths. Fleiss’ kappa ranged from 0.59 to 0.62 for SpaGMD using the median-distance bandwidth and from 0.63 to 0.65 using the 80th-percentile bandwidth, compared with approximately 0.52 for *Y* and 0.48–0.52 for PCA. The 95% confidence intervals for SpaGMD did not overlap those for *Y* or PCA in any setting, so the increase in agreement was statistically significant. PCA, in contrast, did not increase agreement over *Y* and reduced it at the 80% threshold, which suggests that many of its additional SVG calls are method-specific false positives. The highest agreement was obtained with SpaGMD using the 80th-percentile bandwidth and the 90% cumulative variance threshold. Taken together, these results suggest that incorporating spatial information during reconstruction yields fewer, but more concordant, SVG assignments across methods with different statistical assumptions.

We further assessed the sensitivity of these findings to gene filtering by applying a less stringent threshold of 50 total raw counts across all spatial locations, retaining 3,451 genes for analysis (Additional file 1: Fig. S4). The overall SVG detection patterns remained similar: PCA consistently identified more SVGs than either SpaGMD or the observed normalized expression matrix across all four methods, and SVG counts generally decreased as the cumulative variance threshold increased. SpaGMD removed a larger share of the SVGs called from *Y* than with the 100-count threshold, most markedly for MERINGUE and nnSVG. SpaGMD continued to achieve higher inter-method agreement than both *Y* and PCA when using the 80th-percentile bandwidth, although the improvement was smaller than that observed with the 100-count threshold. In contrast, with the median-distance bandwidth, SpaGMD showed only a modest improvement at the 80% cumulative variance threshold and no consistent advantage at the 90% and 95% thresholds. With both bandwidths, the agreement obtained with SpaGMD decreased as the cumulative variance threshold increased. Thus, when lower-count genes were included, the agreement advantage of SpaGMD was retained but reduced with the 80th-percentile bandwidth, was largely lost with the median-distance bandwidth, and was largest at the lowest rank-selection threshold. We discuss the effect of low-count genes, which fit the Gaussian model less well, in the Discussion.

### 2.5 SpaGMD improves internal clustering metrics of spatial gene modules in the mouse olfactory bulb

We next investigated whether adding SpaGMD upstream of an existing spatial gene-module detection workflow, in which SVGs are first detected and then grouped into modules, could improve the resulting modules, using the mouse main olfactory bulb (MOB) dataset. Whereas the breast cancer analysis focused on agreement among SVG detection methods, here we primarily evaluated gene-module clustering quality and spatial expression patterns. After preprocessing (see Methods), the dataset contained 7,365 genes measured across 260 spatial locations. We applied MERINGUE and Giotto independently to the original normalized expression matrix and the SpaGMD reconstruction, using the 80th-percentile spatial bandwidth and ranks selected to explain 80%, 90%, or 95% of the cumulative variance. We used the native workflows of both packages, changing only the input expression matrix, as a practitioner would when incorporating SpaGMD into an existing analysis pipeline. SVGs were therefore identified separately from each representation and subsequently grouped into modules, allowing the two representations to yield different SVG sets and module assignments (see “Real-data analysis workflow” in Methods).

Without ground-truth module labels, we assessed module quality with three internal clustering metrics: the silhouette coefficient, the ratio of between-cluster to within-cluster sum of squares (BCSS/WCSS), and the Davies-Bouldin index (see Methods). All three favor modules whose genes have similar expression profiles that differ from those of genes in other modules. Across all three rank-selection thresholds, MERINGUE modules derived from SpaGMD exhibited higher silhouette coefficients, higher BCSS/WCSS, and lower Davies–Bouldin indices than modules obtained from the original expression matrix (Fig. 5A). Giotto modules also improved with SpaGMD in eight of the nine comparisons, with higher BCSS/WCSS and lower Davies-Bouldin indices at all three thresholds and higher silhouette coefficients at 80% and 90%. The exception was the silhouette coefficient at 95%, which was slightly negative for SpaGMD. These results indicate more compact and better separated module structures in the reconstructed expression space across the evaluated ranks.

**Fig. 5.**
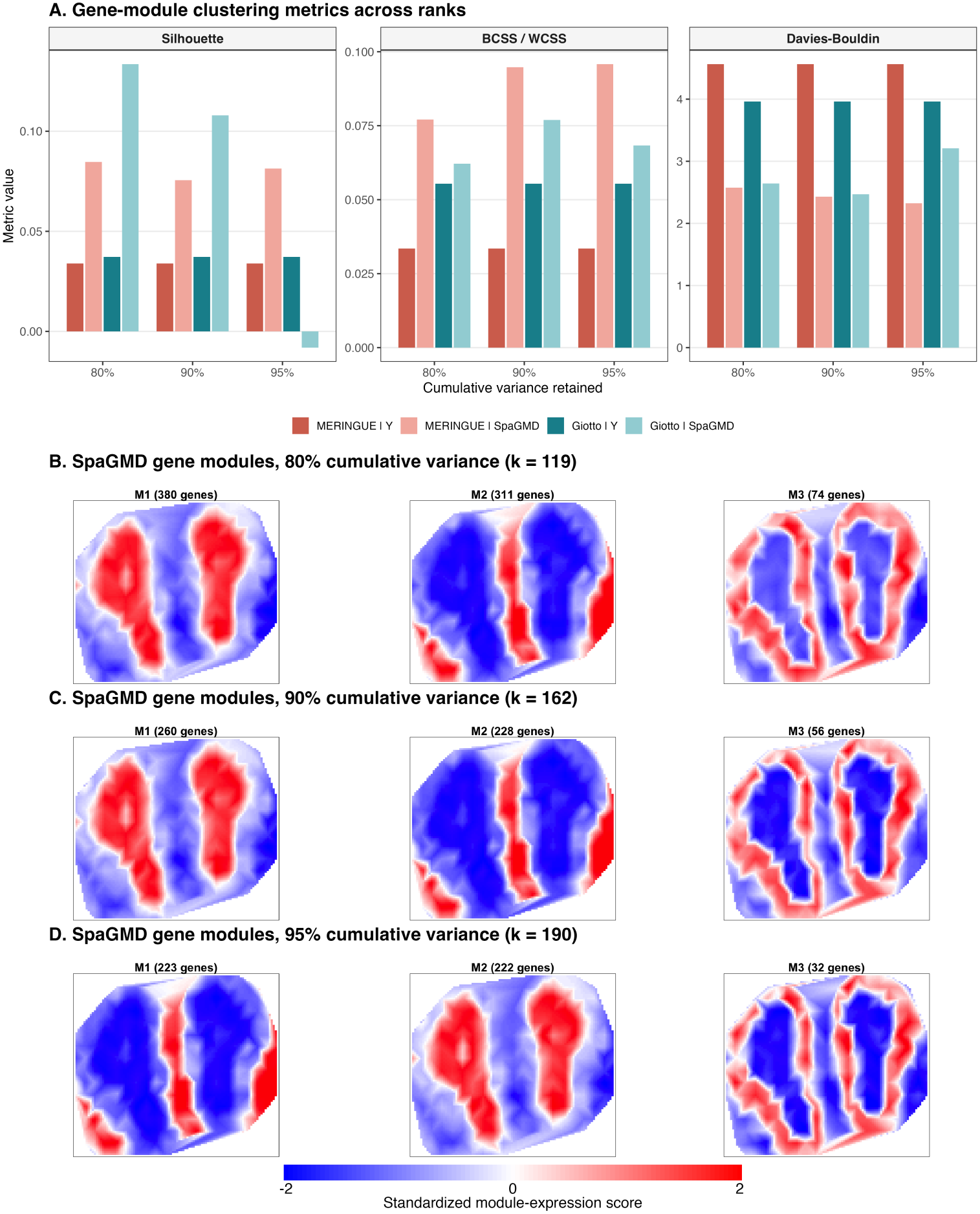
Internal clustering metrics of gene modules and spatial expression patterns following SpaGMD reconstruction in the mouse olfactory bulb. **(A)** Comparison of three gene-module clustering metrics (silhouette coefficient, between-cluster to within-cluster sum-of-squares ratio [BCSS/WCSS], and Davies-Bouldin index) for MERINGUE and Giotto applied to the observed normalized expression matrix (*Y*) and SpaGMD-reconstructed expression matrix across cumulative variance thresholds of 80%, 90%, and 95%. Higher silhouette coefficients and BCSS/WCSS ratios and lower Davies-Bouldin indices indicate more favorable clustering characteristics. Each clustering solution was evaluated in its corresponding expression space (*Y* or SpaGMD reconstruction). Bars for *Y* are identical across thresholds because the observed matrix does not depend on the SpaGMD rank; they are repeated as a reference. **(B-D)** Spatial expression patterns of the three gene modules identified by MERINGUE using SpaGMD-reconstructed expression at cumulative variance thresholds of **(B)** 80%, **(C)** 90%, and **(D)** 95%, corresponding to reconstruction ranks of 119, 162, and 190, respectively. For each module, spatial scores were calculated by averaging gene-wise standardized expression across module genes and subsequently standardizing the resulting scores across spatial locations. Blue indicates lower relative module expression, white indicates approximately average expression, and red indicates higher relative expression. Scores are displayed on a common color scale from −2 to 2. All SpaGMD reconstructions used the 80th-percentile spatial bandwidth.

We next examined whether the spatial expression patterns of the identified modules were sensitive to rank selection. Using the 80th-percentile bandwidth, MERINGUE identified three modules from SpaGMD-reconstructed expression at each cumulative variance threshold (Fig. 5B-D). Although the numbers of genes assigned to individual modules changed across ranks, the three dominant spatial patterns remained visually similar. In particular, the first two patterns appeared in a different module order at the 95% threshold, illustrating that module identifiers do not necessarily correspond across independent clustering runs. These observations suggest that the principal spatial patterns identified by SpaGMD are relatively insensitive to rank selection when using the 80th-percentile bandwidth, even though module composition may vary. Notably, the modules contained known olfactory bulb layer-associated markers. At the 80% threshold, M1 contained *Pcp4* (granule cell layer), M2 contained *Omp* (olfactory nerve layer), and M3 contained *Cdhr1* (mitral cell layer). The observed spatial expression patterns of these markers were consistent with their corresponding module patterns across rank thresholds.

Because gene-module identification depends on the initial selection of SVGs, we also examined how SpaGMD reconstruction affected SVG detection and agreement between MERINGUE and Giotto across rank-selection thresholds, similar to the breast cancer analysis (Additional file 1: Fig. S5). From *Y*, MERINGUE and Giotto identified 886 and 509 SVGs, respectively. Following SpaGMD reconstruction, SVG counts decreased as the cumulative variance threshold increased (MERINGUE: 765, 544, and 477; Giotto: 1,484, 720, and 505 at 80%, 90%, and 95%, respectively). The two workflows therefore responded differently at the lowest threshold: at 80%, Giotto called nearly three times as many SVGs from SpaGMD as from *Y*, whereas MERINGUE called fewer. This difference reflects how Giotto’s binarization-based test responds to low-rank reconstructions (see Discussion). Despite these changes, both workflows identified three modules across the evaluated ranks using the 80th-percentile bandwidth. Agreement between MERINGUE and Giotto SVG assignments was lower for SpaGMD than for *Y* at 80% retained variance, but higher at both 90% and 95%, with the largest improvement at 95%, where the 95% confidence intervals did not overlap (Additional file 1: Fig. S5). Thus, greater inter-method agreement emerged at the higher rank-selection thresholds, although all three major spatial module patterns were already visible at 80%.

We additionally examined sensitivity to spatial bandwidth using the median-distance rule. Under this bandwidth, MERINGUE identified only two modules from SpaGMD-reconstructed expression at each evaluated rank, compared with three modules under the 80th-percentile bandwidth (Additional file 1: Fig. S6). Nevertheless, the two dominant spatial expression patterns remained visually similar across rank choices. This difference depended on how finely the clustering tree was cut. Our analyses used MERINGUE’s most conservative cut (`deepSplit` = 0; see Methods). With a finer cut (`deepSplit` = 3), MERINGUE also identified three modules from the median-bandwidth reconstruction at each threshold, and the third module showed the same pattern surrounding the inner regions as the third module under the 80th-percentile bandwidth, sharing most of its genes at 80% and 90% (33 of 38 and 26 of 34; Additional file 1: Fig. S7). With this cut, the internal clustering metrics of the MERINGUE modules still favored SpaGMD over *Y*. We discuss how the bandwidth and rank interact with tissue structure in the Discussion.

Together, these findings suggest that incorporating SpaGMD into existing SVG detection and gene-module identification workflows can yield more compact and better-separated module structures based on internal clustering metrics. The major spatial expression patterns remained visually similar across the evaluated rank-selection thresholds, whereas the number of identified modules was sensitive to spatial bandwidth.

## 3 Discussion

We have presented SpaGMD, a denoising method that is applied upstream of spatially variable gene (SVG) detection. Rather than adding another SVG test, SpaGMD improves the input to existing ones. In simulations with spatially correlated noise, it recovered the expression signal more accurately than the observed data or a PCA reconstruction and substantially reduced false-positive SVG calls for SPARK-X, nnSVG, HEARTSVG, and MERINGUE. In real data, where the true SVGs are unknown, it generally produced smaller and more concordant SVG lists across detection methods and improved the spatial co-expression modules detected by MERINGUE and Giotto. Together, these results indicate that denoising with SpaGMD before detection makes SVG analysis more reliable and improves the robustness of downstream spatial transcriptomics analyses.

SpaGMD builds on the generalized least-squares matrix decomposition (GMD) [26]. Its effectiveness here comes from choosing its two weighting matrices from the biology and technology of spatial transcriptomics. The location weight 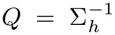 whitens technical noise that is smooth in space, such as transcripts diffusing into neighboring spots [22]. The gene weight *R* = *σ*^2^*I*_*m*_ treats the remaining noise as gene-specific, so that all gene-gene co-expression is assigned to the signal. This choice makes the estimate a projection (Proposition 1): the denoised profile at each location is that location’s own observed profile projected onto a low-dimensional gene subspace, and no expression is averaged across neighbors. This property is central to SVG detection. Smoothing across neighbors introduces spatial autocorrelation into every gene, which SVG tests then report as signal; SpaGMD instead uses spatial information only to determine which gene directions carry signal. The underlying distinction is that biological signals are assumed to exhibit shared low-rank structure across genes, whereas the residual noise is modeled as spatially correlated but independent across genes. SpaGMD uses this structural distinction to identify signal-carrying gene directions.

Because SpaGMD returns a denoised matrix of the same dimension as the input, practitioners can keep their preferred SVG method, and when methods agree more closely, the choice among the union, the intersection, or a single method becomes less consequential. Greater agreement across SVG callers may also reduce uncertainty when selecting SVGs for subsequent analyses. Our sensitivity analyses showed that the main findings were generally consistent across the evaluated settings, although the magnitude of improvement depended on the spatial bandwidth, and gene-filtering criterion in real-world datasets.

The detection methods did not respond to denoising in the same way. Most called fewer SVGs from the SpaGMD reconstruction, but Giotto’s `binSpect` called nearly three times as many from the mouse olfactory bulb reconstruction at the 80% threshold as from the observed data, and roughly the observed number at 95%. Giotto’s SVG tests are known to be poorly calibrated, with among the highest false discovery rates in a benchmark with known SVGs [21]. `binSpect` binarizes each gene’s expression and tests whether its high-expression spots are neighbors of one another [37]. In a rank-*K* reconstruction, every gene’s profile is a combination of the same *K* component scores (Proposition 1). When *K* is small, many genes share the same few spatial patterns and, after binarization, form the contiguous regions that `binSpect` detects; as *K* increases, more gene-specific variation is retained. MERINGUE, which tests continuous expression, was less affected, so higher rank thresholds may be preferable when SpaGMD is combined with binarization-based tests.

Under the median bandwidth, the third module was distinct in *Y* but merged with its neighbor in the SpaGMD reconstruction, and it separated again only with a finer tree cut (Additional file 1: Figs. S6 and S7). A possible explanation is that, as *h* decreases, Σ_*h*_ approaches the identity and SpaGMD approaches an unweighted low-rank truncation, which keeps the directions of largest variance. The differences between adjacent thin layers likely carry little variance, so part of them is discarded together with the noise, whereas a larger *h* gives fine-scale variation more weight before truncation, so these differences are retained. *Y* is not truncated, so it keeps these differences along with the noise.

SpaGMD depends on two tuning parameters, the bandwidth *h* and the rank *K*, and assumes that the noise covariance is captured by the Gaussian kernel; a misspecified covariance or an overly small rank could weaken weak or spatially localized signals. The two applications suggest how this dependence varies with the tissue.

First, the choice of rank mattered less when the spatial signal was strong. The olfactory bulb has a pronounced laminar organization, and its module patterns were stable across rank thresholds (Fig. 5), because a strong signal dominates the leading components. In the breast cancer section, modules were much less distinct (Additional file 1: Fig. S8), and agreement depended more on the rank threshold and on gene filtering: including lower-count genes reduced the gain, which was then largest at the lowest threshold (Additional file 1: Fig. S4), because the added genes contribute noise that higher thresholds retain as signal. Second, the bandwidth determines which spatial scales are treated as noise, and it mattered in both tissues. The 80th-percentile bandwidth gave higher agreement in breast cancer and three modules rather than two in the olfactory bulb, suggesting that the technical correlation extends beyond the median distance between spots. A larger *h* gives less weight to large-scale variation, and thus relatively more weight to fine-scale differences, before the rank is truncated. This is consistent with the olfactory bulb results: the third module, which was distinct in *Y* and under the 80th-percentile bandwidth, merged with its neighbor under the median bandwidth and separated only with a finer tree cut (Additional file 1: Figs. S6 and S7). Because the rank threshold is applied to the spectrum of the whitened data, *h* and *K* also interact, and two tissues are not enough to support fixed default settings; the best choices are likely to depend on the tissue, platform, and gene filtering.

This motivates selecting *h* and *K* from the data. Because SpaGMD is a maximum likelihood estimator, *h* and *K* could be selected by statistical model selection. Under the matrix-variate Gaussian model, the profile likelihood includes the term 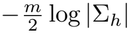 and is therefore comparable across bandwidths, so *h* can be estimated by maximizing it over a grid, and *K* can be chosen jointly by the Bayesian information criterion [38], which penalizes the *K*(*n* + *m − K*) free parameters of a rank-*K* matrix. Alternatively, because whitening makes the noise independent with a common variance, thresholds from random matrix theory [39] can be applied directly to the singular values of the whitened data 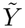 .

SpaGMD models normalized, log-transformed expression with a matrix-variate normal distribution. Gaussian models of normalized expression are standard for SVG detection [14, 16, 18], and the matrix-variate normal distribution has recently been adopted for spatially informed co-expression analysis [34]. Like these models, SpaGMD is best suited to genes with moderate to high expression, and, following the MERINGUE workflow [17], we removed genes with very low total counts. Consistent with this, lowering the breast cancer filter from 100 to 50 total counts reduced the gain in agreement (Additional file 1: Fig. S4); sparse, low-count genes are poorly described by a normal distribution even after log transformation. A count-based extension, such as a Poisson or negative binomial model whose latent log-mean has the matrix-variate structure of SpaGMD, or a Gaussian copula with count marginals [40], would extend SpaGMD to lowly expressed genes, much as GLM-PCA extends PCA to counts [41].

The closed-form algorithm also scales readily. Only the leading singular triplets are needed, and the total weighted variance in the rank-selection rule equals 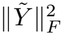, so fast truncated SVD algorithms [42, 43] and partial eigensolvers can be substituted without changing the estimator. For platforms that profile hundreds of thousands of locations [6, 10], the *O*(*n*^3^) factorization of the spatial matrix becomes the bottleneck. Because SpaGMD requires only the precision matrix *Q*, it can use spatial models that specify *Q* directly in sparse form, such as nearest-neighbor Gaussian processes [44], which nnSVG uses for scalable SVG detection [18].

Finally, we focused on overall SVGs. The denoised matrix can also be supplied to methods for cell-type-specific or spatial-domain-marker SVGs [13], and the framework extends directly to three-dimensional coordinates and to multiple tissue sections.

## 4 Conclusions

SpaGMD is a fast, method-agnostic denoising step that sits upstream of SVG detection in spatial transcriptomics. By weighting the decomposition with the inverse spatial covariance of the noise and treating the remaining noise as gene-specific, it removes spatially correlated noise without averaging expression across locations. Across simulations and real tissues, SpaGMD reduced false-positive SVGs, increased agreement among SVG detection methods, and improved the detection of spatial co-expression modules. Practitioners can therefore keep their preferred SVG method and obtain more reliable results.

## 5 Methods

### 5.1 Data Model and assumptions

We consider a spatial transcriptomic study in which gene expression measurements are collected for *m* genes across *n* spatial locations. Let *s*_*i*_ ∈ ℝ^2^, *i* = 1, …, *n*, denote the two-dimensional spatial coordinates for cell or spot *i*, where *s*_*i*_ = (*s*_*i*1_, *s*_*i*2_)^*T*^. Although we focus on two-dimensional spatial coordinates, the framework naturally extends to three-dimensional settings. Let *Y* ∈ ℝ^*n×m*^ denote the library-size-normalized and log-transformed gene expression matrix, where rows correspond to spatial locations and columns correspond to genes, so that entry *Y*_*ij*_ represents the expression of gene *j* at spatial location *i*. To recover the underlying spatial signal, we assume the following additive decomposition:

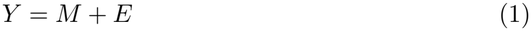

where *M* ∈ ℝ^*n*×*m*^ is a rank-*K* signal matrix and *E* ∈ ℝ^*n*×*m*^ is a residual noise matrix.

We further assume the residual matrix follows a matrix-variate normal distribution:

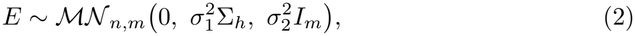

where 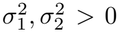 are the noise variances, Σ_*h*_ ∈ ℝ^*n*×*n*^ encodes the covariance structure between spatial locations described below, and *I*_*m*_ ∈ ℝ^*m*×*m*^ encodes the noise covariance structure between genes.

Writing 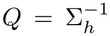, we express the signal through its generalized singular value decomposition,

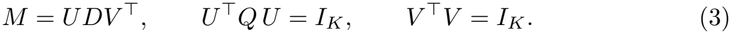

Here, *U* ∈ ℝ^*n*×*K*^ captures spatial latent factors, *D* ∈ ℝ^*K*×*K*^ is a diagonal matrix of generalized singular values *d*_1_ ≥ … ≥ *d*_*K*_ *>* 0, and *V* ∈ ℝ^*m*×*K*^ contains gene loadings onto the latent factors. Every rank-*K* matrix admits such a decomposition [26], so (3) does not restrict *M* ; the constraint *U*^⊤^*QU* = *I*_*K*_ instead determines how the spatial factors are normalized, and it has a natural multivariate interpretation. The *i*th row of *U* is the *K*-dimensional representation of location *i*, and we assume that these representations share the spatial correlation structure of the noise. Indeed, writing 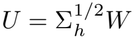, the constraint is equivalent to *W*^⊤^*W* = *I*_*K*_, so *U* is an orthonormal basis that has been spatially correlated through Σ_*h*_. Equivalently, the constraint is the sample counterpart of *U* ∼ *MN* _*n,K*_(0, Σ_*h*_, *n*^−1^*I*_*K*_), for which E(*U*^⊤^*QU*) = *n*^−1^ tr(*Q*Σ_*h*_) *I*_*K*_ = *I*_*K*_: the *K* factors are uncorrelated with one another, and the representations of different locations are correlated according to Σ_*h*_, with the same spatial range *h* as the noise. Under this normalization, 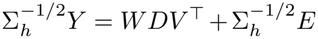, in which the signal has orthonormal spatial factors and the noise has independent 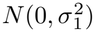 entries; SpaGMD exploits this transformation in Section 5.2.

#### Rationale for the model

The two components of the model encode different kinds of structure. The noise *E* is spatially correlated but independent across genes. Spatial correlation arises because technical artifacts, such as the diffusion of transcripts into neighboring spots [22] and spatial variation in capture efficiency, affect nearby locations similarly; the kernel Σ_*h*_ describes such smooth, positively correlated noise, with *h* controlling its spatial range. Independence across genes reflects the assumption that, once shared biological programs are absorbed into the signal, the remaining technical variation is gene-specific; gene–gene co-expression is therefore modeled through *M*, not through *E*. The signal, in turn, is low-rank. Programs without spatial structure are also allowed, since *u*_*k*_ need not vary smoothly. This contrast is what allows the signal to be separated from spatially correlated noise: both may vary smoothly across the tissue, but the signal is concentrated in *K* directions shared across genes, whereas the noise has no low-rank structure across genes.

#### Spatial covariance

To incorporate spatial geometry, we construct Σ_*h*_ using a Gaussian kernel evaluated at the observed spatial coordinates. Prior to spatial kernel construction, spatial coordinates are rescaled to preserve the tissue aspect ratio while normalizing the spatial domain. Specifically, for spatial location *i* and coordinate dimension *d* ∈ *{*1, 2*}*, we defined

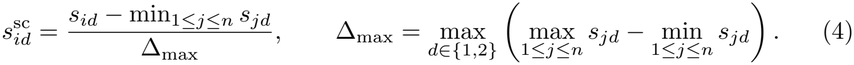

Here, *s*_*id*_ denotes coordinate *d* of spatial location *i*, and Δ_max_ is the maximum observed coordinate range across the two spatial dimensions. By applying the same scaling factor to both dimensions, this transformation preserves relative Euclidean distances and the tissue aspect ratio, while normalizing the longest coordinate range to one, similar to Ghosh et al.[45]. This ensures that bandwidth parameters are comparable across datasets. With normalized coordinates, the Gaussian kernel matrix Σ_*h*_ is defined as

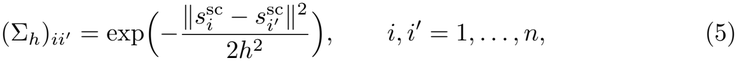

where 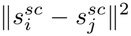 is the squared euclidean distance between scaled spatial locations *s*_*i*_ and *s*_*j*_, and *h >* 0 is a bandwidth parameter controlling the spatial scale of dependence. Smaller values of *h* produce highly localized spatial dependence, whereas larger values yield smoother, more global spatial structure. Because Σ_*h*_ has unit diagonal, 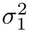 in (2) is the noise variance of each entry. In practice, Σ_*h*_ is normalized to have unit spectral norm prior to inversion to ensure numerical stability; this rescaling does not change the SpaGMD estimate, because it only rescales the objective.

### 5.2 Estimation of the signal by SpaGMD

Given *h* and *K*, SpaGMD estimates the signal by maximum likelihood under (1)–(2). Up to constants, the log-likelihood is 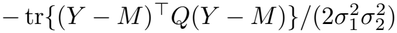, so for any 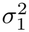 and 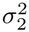, the estimator solves the weighted low-rank approximation problem

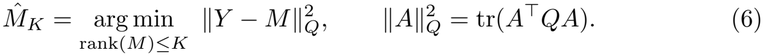

Problem (6) is a special case of the generalized least-squares matrix decomposition (GMD) [26], which, for general row and column weights *Q* and *R*, solves

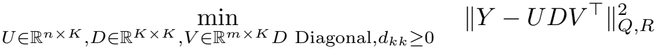

subject to orthonormality constraints *U*^⊤^*QU* = *I*_*K*_, *& V* ^⊤^*RV* = *I*_*K*_, where the weighted Frobenius norm is defined as 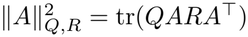. This objective is equivalent to maximum likelihood estimation of *M* under the matrix-variate normal model, and reduces to standard PCA when *Q* = *I*_*n*_ and *R* = *I*_*m*_. SpaGMD corresponds to 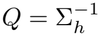 and *R* = *I*_*m*_. The GMD solution is obtained via a generalized singular value decomposition, yielding components ordered by their contribution to the weighted reconstruction error. The overview of the process is displayed in Fig. 1*A*.

#### Algorithm

Allen et al. [26] solve GMD with an alternating power method that extracts one component at a time and then deflates the data. For SpaGMD we instead use a closed-form solution that requires a single matrix factorization and a single singular value decomposition (SVD), summarized in Algorithm 1. Let *Q* = *L*^⊤^*L* be the Cholesky factorization of *Q*, with *L* upper triangular. Because *L*Σ_*h*_*L*^⊤^ = *I*_*n*_, the transformed noise *LE* has independent 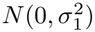 entries; multiplying by *L* thus *whitens* the spatially correlated noise. Moreover, 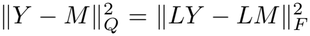, so (6) becomes an ordinary low-rank approximation of the whitened data 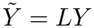, which is solved by its truncated SVD (Eckart–Young theorem [46]). Mapping the solution back gives 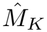, and the resulting factors satisfy the constraints in (3). The Cholesky factorization costs *O*(*n*^3^) operations and the SVD costs *O*(*nm* min(*n, m*)). Both are computed once for a given *h*, and the estimates for all ranks *K* follow from the same SVD, so analyses over several ranks require no refitting. The closed-form solution is identical to that of the power method but is substantially faster for the problem sizes considered here.

##### Proposition 1

*Let Q be positive definite and R* = *I*_*m*_. *Then* 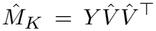, *where the columns of* 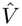 *are the leading K eigenvectors of Y* ^⊤^*QY* .

*Proof* From the SVD in Algorithm 1, 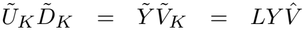. Hence 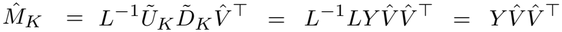. The right singular vectors of 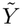 are the eigenvectors of 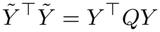.

##### Algorithm 1

SpaGMD

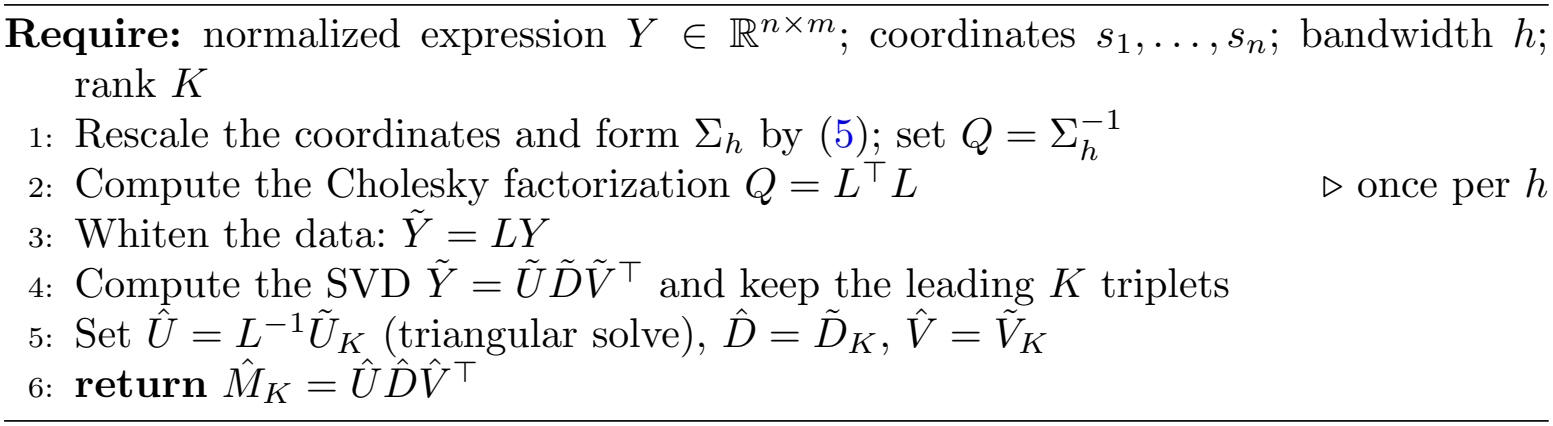

Proposition 1 clarifies what SpaGMD does and does not do. The denoised profile at location *i*, the *i*th row of 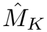, is the projection of the observed profile at that same location onto a *K*-dimensional gene subspace; SpaGMD does not average expression across neighboring locations. The spatial covariance enters only through how this subspace is estimated: PCA uses the leading eigenvectors of *Y* ^⊤^*Y*, whereas SpaGMD uses those of *Y* ^⊤^*QY*, in which variation along directions dominated by spatially correlated noise is down-weighted.

#### Rank selection

The number of retained components *K* is selected data-adaptively by retaining the minimum number of components that cumulatively explain at least a pre-determined cutoff *c* (e.g., 95%) of the total weighted variance, defined as 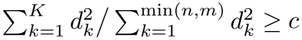. The resulting denoised matrix 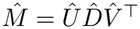 serves as input to downstream analyses. In the simulations and real-data analyses below, we use 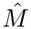 for SVG detection and spatial co-expression module discovery, and compare the results with those obtained from the observed *Y* and from PCA.

### 5.3 Simulation design

We conducted a series of simulations to comprehensively evaluate the performance of SpaGMD in recovering spatially structured gene expression and improving downstream SVG detection and gene-module identification. Specifically, we compared the observed expression matrix *Y* with low-rank reconstructions obtained from conventional principal component analysis (PCA) and SpaGMD. Data were generated from model (1)–(2), with a signal matrix designed to contain both spatial and non-spatial programs.

#### Spatial coordinates and data-generating model

For each simulation replicate, we generated *n* spatial locations independently from a uniform distribution over the unit square, with coordinates,

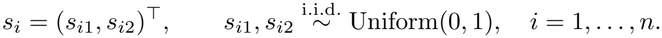

Coordinates were subsequently transformed using the aspect-ratio-preserving scaling procedure described in Section 5.1. Next, we generated the observed expression matrix *Y* ∈ ℝ^*n*×*m*^ according to

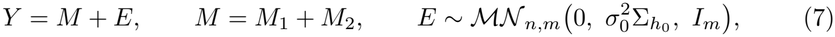

which is model (1)–(2) with true bandwidth *h*_0_ and true noise variance 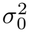, where *M*_1_ represents the spatially structured mean expression of true SVGs, *M*_2_ represents non-spatial structured expression, and *E* denotes residual matrix-normal noise. Let *m*_1_ and *m*_2_ denote the numbers of spatially variable and non-spatially variable genes, respectively, with *m* = *m*_1_ + *m*_2_. A prespecified fraction *ρ* of genes was designated as spatially variable, such that *m*_1_ = round(*ρm*) and *m*_2_ = *m* − *m*_1_. The matrices *M*_1_ and *M*_2_ can be viewed as *n* × *m*_*k*_, *k* = 1, 2 matrices supported on disjoint groups of gene columns. Thus, their sum defines the true mean expression matrix *M* = *M*_1_ +*M*_2_. Both parts are low-rank, as described below.

#### Generation of spatial expression patterns

For *m*_1_ spatially variable genes (SVGs), the mean expression for gene j was defined as (*M*_1_)_*ij*_ = *a*_spatial_*f*_*g*(*j*)_(*s*_*i*_), where *a*_spatial_ controls the spatial signal strength and *g*(*j*) is the spatial pattern assigned to gene *j*, one of: (i) block, a rectangular region centered at (0.5, 0.5) with width 0.3 and height 0.2, assigned values of 1 inside and −1 outside; (ii) ring, centered at (0.6, 0.4), with values of 1 within radius 0.1, −1 between radii 0.1 and 0.2, and 0 elsewhere; and (iii) hotspot, the sum of three Gaussian radial functions centered at (0.2, 0.8), (0.4, 0.2), and (0.8, 0.6), each with bandwidth 0.04. The SVGs were allocated among these patterns in a 4:4:1 ratio, respectively. All genes assigned to the same pattern share the same mean profile, so rank(*M*_1_) = *K*_sp_, the number of patterns represented by at least one gene (*K*_sp_ = 3 in all settings considered here). Spatial coordinates were independently regenerated for each simulation replicate, while the pattern centers, shapes, and bandwidths remained fixed. For each pattern, a single simulated realization is shown in Fig. 1*B*.

#### Generation of non-spatial expression patterns

For *m*_2_ non-SVGs, we used low-rank latent factor model to generate structured low-dimension expression variation that was not explicitly associated with spatial coordinates. Specifically, we independently generated 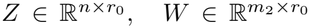, with entries 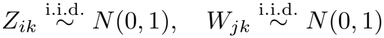. Then, the unscaled non-spatial signal was then constructed as *M*_2,raw_ = *ZW*^⊤^. Each column of *M*_2,raw_ was centered and standardized across spatial locations. Denoting the standardized matrix by 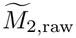, the final non-spatial component was given by 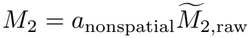, where *a*_nonspatial_ *>* 0 controls the magnitude of non-spatial structured expression. We fixed *r*_0_ = 5 throughout the simulation study. Hence rank(*M*_2_) = min(*r*_0_, *m*_2_), and because the rows of *Z* are independent across locations, these programs have no spatial structure. The true rank of the signal is therefore *K*_true_ = *K*_sp_ + min(*r*_0_, *m*_2_), which equals 8 in the baseline setting. The resulting spatial and non-spatial gene columns were concatenated and randomly permuted to obtain *M* .

#### Generation of spatially correlated noise

Residual noise was sampled from a matrix-variate normal distribution with spatial dependence among locations and independent gene-wise residual covariance. Specifically, we used the Gaussian kernel 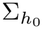 in (5), evaluated at the scaled coordinates with the true noise bandwidth *h*_0_ *>* 0. The residual matrix was generated as 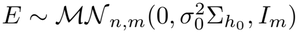, where 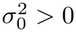 is the noise variance of each entry. Increasing 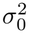 increases the magnitude of residual variation, whereas *h*_0_ controls the spatial range of noise correlation. Finally, the observed expression matrix was obtained by adding the generated noise to the true mean matrix, *Y* = *M* + *E*. When SpaGMD is fitted, the bandwidth *h* need not equal *h*_0_; we study this mismatch below.

#### Simulation settings and sensitivity analysis

The baseline simulation contained *n* = 500 spatial locations and *m* = 150 genes, of which 60% were designated as SVGs. The resulting baseline design consisted of 40 block genes, 40 ring genes, 10 hotspot genes, and 60 non-spatial genes. The baseline spatial and non-spatial signal scales were *a*_spatial_ = 1.0 and *a*_nonspatial_ = 1.5, respectively, while the noise variance and true noise bandwidth were 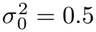 and *h*_0_ = 0.5. The non-spatial rank was fixed at *r*_0_ = 5, so that *K*_true_ = 8.

We performed a one-factor-at-a-time sensitivity analysis by varying individual parameters while keeping the remaining parameters at their baseline values. Specifically, we considered, 1) Number of spatial locations: *n* ∈ *{*100, 500, 1000*}*; 2) Number of genes: *m* ∈ *{*150, 500*}*; 3) True noise bandwidth: *h*_0_ ∈ *{*0.20, 0.50, 0.80*}*; 4) SVG proportion: *ρ* ∈ *{*0.10, 0.20, 0.50, 0.60, 0.80*}*; 5) Spatial signal scale: *a*_spatial_ ∈ *{*0.30, 0.60, 1.00, 1.60*}*; 6) Noise variance: 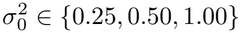; 7) Non-spatial signal scale: *a*_nonspatial_ ∈ *{*0.50, 1.50, 3.00*}*. After removing repeated baseline configurations, the simulation design contained 17 unique parameter combinations (each set includes the baseline value, which is counted once; Supplementary Table S1). This design allowed us to investigate how sample size, the number and proportion of SVGs, spatial dependence, and the relative strengths of spatial and non-spatial variation influence reconstruction and downstream analyses. Finally, for each scenario, we performed 100 Monte Carlo replicates.

#### Signal-to-noise characterization

For each simulated dataset, we computed the realized contributions of the spatial and non-spatial signal components relative to the generated noise. In particular, we defined

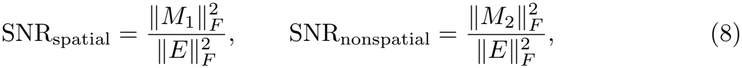

where ∥ · ∥_*F*_ denotes the Frobenius norm. The overall realized signal-to-noise ratio was similarly defined as 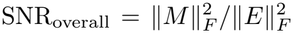. Because the spatial and non-spatial signal components occupy disjoint gene columns, their squared Frobenius norms are additive. These ratios were calculated from the generated matrices to characterize realized signal strengths and were not imposed as separate simulation parameters.

#### Signal recovery

For each simulated expression matrix *Y*, we obtained several SpaGMD reconstructions (Algorithm 1) and, as a benchmark, a PCA reconstruction. For SpaGMD, spatial dependence was incorporated using the inverse of a Gaussian spatial covariance matrix constructed from the observed coordinates. In the primary analysis, we reconstructed the expression matrix using the true rank of the underlying mean matrix, *K*_true_, and the true bandwidth *h*_0_. We considered three bandwidth-selection strategies: the true noise generating bandwidth *h*_0_, the median pairwise spatial distance, and the 80th percentile of pairwise spatial distances. The latter two bandwidths were calculated from the normalized spatial coordinates and do not use *h*_0_. For bandwidth sensitivity, the rank was held at *K*_true_. To evaluate sensitivity to rank selection, we also considered ranks determined by cumulative explained weighted-variance thresholds of 80%, 90%, and 95%, as well as an overestimated rank *K*_true_ +2, subject to the available number of components. For rank sensitivity, the bandwidth was fixed at its true generating value. The PCA reconstruction, computed from the column-centered *Y* with the column means added back, was used as a non-spatial baseline for comparison with SpaGMD and was computed at the same ranks. Reconstruction accuracy was assessed using the relative Frobenius reconstruction error (RRE)

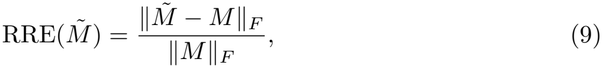

where 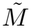 is the observed matrix *Y* (no denoising) or the corresponding PCA or SpaGMD reconstruction.

#### Evaluation of SVG detection

SpaGMD is designed as a preprocessing step that sits upstream of any SVG detection method; we therefore evaluated how it affects the downstream detection of true SVGs. Specifically, we evaluated SVG detection using four existing methods: SPARK-X [16], MERINGUE [17], HEARTSVG [19], and nnSVG [18]. nnSVG is a kernel-based method using random-effect regression framework. SPARK-X is also kernel-based method but uses dependence test instead. HEARTSVG is instead a kernel-free method which uses dependence test. Lastly, MERINGUE is graph-based SVG detection method. These four representative methods were chosen as they are based on different statistical framework. Each method was applied separately to the observed matrix *Y*, the PCA reconstruction 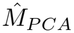, and the SpaGMD reconstruction 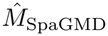. The true mean expression matrix was additionally included as a reference input for SVG detection. A gene was declared an SVG if its Benjamini–Hochberg (BH)-adjusted *p* value was below 0.05, with BH correction applied separately for each SVG detection method and input matrix. Genes in *M*_1_ are true SVGs and genes in *M*_2_ are not. For each method and input, the type I error was the proportion of non-SVGs declared SVGs, and the power was the proportion of true SVGs declared SVGs, computed both overall and separately for each pattern and averaged over the 100 replicates.

#### Evaluation of spatial gene-module identification

We further evaluated spatial gene-module identification to assess the impact of SpaGMD on downstream analysis. Because the simulated SVGs follow three known patterns, the target is to recover the three corresponding gene modules. To isolate clustering performance from SVG selection errors, we only applied clustering to the known true SVGs in each simulated dataset. The generating spatial patterns (block, ring, and hotspot) served as ground-truth module labels. We used two existing frameworks from MERINGUE[17] and Giotto [37] for spatial gene module detection by following their intended pipelines. Specifically, for MERINGUE, we constructed a binary spatial adjacency matrix using `getSpatialNeighbors()`, which identifies neighboring locations through Delaunay triangulation (equivalently, shared Voronoi boundaries). Using this adjacency matrix, we computed pairwise spatial cross-correlations among the true SVGs, measuring the association between the expression of one gene at a location and that of another gene at neighboring locations. The resulting cross-correlation matrix was subjected to hierarchical clustering with Ward’s linkage (`ward.D`), followed by dynamic tree cutting with `deepSplit` = 0, the most conservative of MERINGUE’s settings, to identify spatial gene modules. For Giotto, we similarly constructed a spatial neighborhood network using Delaunay triangulation, with a minimum of two neighbors per location. Unlike MERINGUE, Giotto incorporates spatial information by first smoothing each gene’s expression across neighboring locations in this network.

Pairwise Pearson correlations were then computed between the spatially smoothed gene-expression profiles, and genes were grouped using hierarchical clustering with Ward’s linkage using package’s defaults. The number of Giotto modules was set equal to the number identified by MERINGUE for the corresponding expression representation, with a minimum of two modules, so that the two procedures are compared at the same number of modules.

Clustering using the observed matrix *Y* and the SpaGMD reconstructions was evaluated under the bandwidth and rank-selection scenarios described above. Agreement with the known gene-module assignments was quantified using the adjusted Rand index (ARI) [47], normalized mutual information (NMI) [48], and cluster purity. The ARI measures pairwise agreement between two partitions, corrected for chance; it equals 1 for identical partitions, has expectation 0 for random labels, and can be negative. The NMI is the mutual information between the two partitions, normalized to lie between 0 (independent) and 1 (identical). Purity is the proportion of genes whose module’s most common true pattern matches their own pattern, and lies between 0 and 1. For all three metrics, higher values indicate better recovery. Because purity increases trivially as the number of modules grows, we treat the ARI as the primary metric. Genes without an assigned module were excluded from these agreement calculations, and the numbers of evaluated and unassigned genes were recorded.

Together, the reconstruction, SVG detection, and gene-clustering experiments were designed to assess whether SpaGMD can recover true spatial signals more accurately and support downstream analyses under varying levels of spatial signal, non-spatial structure, and spatially correlated measurement noise.

### 5.4 Real-data analysis workflow

We evaluated SpaGMD using two publicly available spatial transcriptomics datasets: a human breast cancer tissue section [7] and a mouse main olfactory bulb (MOB) dataset [17]. Because the true SVGs are unknown in real data, false-positive rates and power cannot be measured directly. We therefore used these datasets to examine two consequences that the simulations predict for a denoising step placed upstream of existing methods: first, that SVG detection methods applied to the SpaGMD-denoised data agree more closely with one another; and second, that spatial gene modules detected from the denoised data are more coherent and biologically interpretable.

#### Human breast cancer dataset

The human breast cancer spatial transcriptomics dataset was originally generated by Ståhl et al. [7] and is available through the SPARK package [15]. The dataset contains spatially resolved gene-expression counts and corresponding tissue coordinates. The version distributed with the SPARK package is the *Breast cancer Layer 2* section available from the Spatial Transcriptomics Research website (http://www.spatialtranscriptomicsresearch.org). Dataset contains 14,789 genes measured on 251 spots. Genes with fewer than 100 total raw counts summed across all 251 spatial locations were excluded, leaving 1,510 genes for analysis. Because gene-filtering thresholds may vary depending on analytical objectives and the desired balance between retaining low-abundance genes and reducing sparsity, we also performed a sensitivity analysis using a less stringent threshold of 50 total raw counts across all spatial locations, as previously applied to the same breast cancer dataset by Chen et al. [49], retaining 3,451 genes for analysis. The retained expression matrix was normalized for library size using `MERINGUE::normalizeCounts()`[17], which divides the counts at each spot by the spot’s total count and multiplies by 10^6^ (counts per million), and log-transformed with a pseudocount of 1.

#### Mouse main olfactory bulb (MOB) dataset

We additionally analyzed the mouse main olfactory bulb dataset distributed with the MERINGUE package [17]. Raw expression counts and spatial coordinates were obtained from the package’s `mOB` dataset. To be consistent with the original analysis, we followed the MERINGUE preprocessing workflow described in its tutorial. Specifically, we applied `cleanCounts()` to retain genes with at least 100 total counts and spatial locations with a minimum library size of 100 counts, resulting in 7,365 genes measured at 260 spots. The filtered data were subsequently normalized using `normalizeCounts()` as for the breast cancer data.

#### SpaGMD reconstruction and parameter selection

For each dataset, SpaGMD (Algorithm 1) was applied to the normalized matrix *Y*, with Σ_*h*_ the Gaussian kernel (5) evaluated at the scaled spot coordinates, 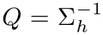, and *R* = *I*_*m*_, exactly as in the simulations. Because the noise bandwidth is unknown in real data, we used the two data-driven bandwidths evaluated in the simulations (Section 5.3): the median and the 80th percentile of pairwise distances between scaled spatial locations. The rank *K* was selected by the cumulative weighted-variance rule of Section 5.2, with cutoffs *c* = 80%, 90%, and 95%. For the breast cancer SVG analysis, we additionally computed PCA reconstructions as in the simulations, with the rank selected by the same rule applied to the PCA eigenvalues. The resulting SpaGMD estimate 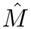 was used in all downstream analyses in place of *Y* .

#### SVG detection and cross-method agreement

For the breast cancer dataset, SVG detection was performed using the same four methods used in the simulations: SPARK-X, MERINGUE, HEARTSVG, and nnSVG. Each method was applied separately to the observed normalized expression matrix *Y*, the PCA reconstructions, and the SpaGMD reconstructions. If spatially correlated noise contributes to the disagreement among SVG methods, denoising should increase their agreement. To quantify agreement among the four SVG detection methods, we calculated Fleiss’ kappa [50] and the corresponding 95% confidence intervals based on their binary SVG/non-SVG assignments for the same set of genes. Fleiss’ kappa compares the observed agreement, the proportion of method pairs that make the same call for a gene, averaged over genes, with the agreement expected by chance given each call’s overall frequency. It equals 1 when all methods make the same call for every gene and 0 when their agreement is no better than chance. We describe kappa values with the conventional benchmarks of Landis and Koch [51] (e.g., 0.41–0.60, moderate; 0.61–0.80, substantial). Agreement was evaluated separately for each expression representation, bandwidth, and rank-selection setting. For the MOB dataset, agreement between the SVG calls of the two module-detection workflows, MERINGUE and Giotto (described below), was quantified with the same statistic. To compare the overall strength of spatial association detected from each representation, we also plotted, for each breast cancer SVG method, the observed − log_10_ raw *p*-values against their expected quantiles under a uniform null distribution (Q-Q plots).

#### Spatial gene-module identification

We further evaluated the effects of SpaGMD denoising on spatial gene-module identification using MERINGUE and Giotto. In the simulations, modules were detected among the known true SVGs. In real data the true SVGs are unknown, so we followed the native workflow of each package, in which SVGs are first detected and then grouped into modules. For MERINGUE, SVGs were genes with significant spatial autocorrelation by Moran’s *I* test (Benjamini–Hochberg-adjusted *p <* 0.05), after MERINGUE’s filter that removes genes whose autocorrelation is driven by fewer than 5% of the spots. For Giotto, we used `binSpect` [37]. This procedure uses *k*-means binarization (*k* = 2) to classify each gene’s expression into high- and low-expression groups, followed by Fisher’s exact test to assess whether high-expression spots are enriched among neighboring spots in the spatial network (FDR *<* 0.05). Both procedures were applied separately to *Y* and to 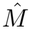, so that each representation yields its own SVG set, and modules were then detected among these SVGs by the clustering procedures described in Section 5.3. Although PCA was included as a conventional, spatially unaware reconstruction baseline in the SVG detection analysis, it was not included in the downstream module analysis, which was designed to evaluate the effect of SpaGMD preprocessing on the native MERINGUE and Giotto workflows.

Unlike the simulations, the true module membership of each gene is unknown, so agreement metrics such as ARI, NMI, and purity cannot be computed. We therefore used internal validation metrics, which assess how compact and well separated the modules are using only the clustered data. Clustering quality was evaluated separately for each expression representation using the silhouette coefficient [52], the ratio of between-cluster to within-cluster sum of squares (BCSS/WCSS) [53], and the Davies-Bouldin index [54]. All three were computed from Euclidean distances between the expression profiles of genes across spots, in the representation used for clustering. Higher silhouette and BCSS/WCSS values indicate better separation, whereas lower Davies-Bouldin values indicate better clustering quality.

## Supplementary information

**Additional file 1: Supplementary figures, tables, and sensitivity analyses**. This file contains additional simulation results examining the sensitivity of SpaGMD to spatial bandwidth selection (Fig. S1), the numbers of spatial locations and genes (Fig. S2), and the proportion of true SVGs (Fig. S3). It also includes supplementary analyses of SVG detection in human breast cancer tissue under an alternative gene-filtering threshold (Fig. S4) and SVG detection and inter-method agreement in the mouse olfactory bulb (Fig. S5), gene modules in the mouse olfactory bulb with the median-distance bandwidth (Fig. S6), and gene modules in human breast cancer tissue (Fig. S8). Simulation parameter settings (Table S1) are provided.

## Acknowledgements

This work utilized the Alpine High-Performance Computing resource at the University of Colorado Boulder. Alpine is jointly funded by the University of Colorado Boulder, the University of Colorado Anschutz, Colorado State University, and the National Science Foundation (award 2201538).

## Declarations

### Funding

This research was supported by National Institutes of Health (NIH) Grant R35GM159674 (J.S. and Y.W.)

### Conflict of interest

The authors declare no conflicts of interest related to this manuscript.

### Ethics approval and consent to participate Not applicable

This study involved computational simulations and secondary analyses of previously published, publicly available spatial transcriptomics datasets. No new human or animal samples were collected.

Consent for publication

### Data availability

The human breast cancer and mouse main olfactory bulb spatial transcriptomics datasets analyzed in this study are publicly available from their original sources, as described in the Methods section.

### Materials availability

Not applicable

### Code availability

SpaGMD software (for R version 3.6.0 or later) is available at https://github.com/jinalshah05/SpaGMD

### Author contribution

YW developed the methodological framework, conceived and supervised the study. JS performed the simulation analyses and real-world application and built the code into a runnable package. All authors wrote and approved the manuscript.

If any of the sections are not relevant to your manuscript, please include the heading and write ‘Not applicable’ for that section.

## Appendix A Section title of first appendix

## Notes

### Competing Interest Statement

The authors have declared no competing interest.

