## Supplementary Figures for "SpaGMD: spatial generalized matrix decomposition denoising improves the reliability of spatially variable gene detection and spatial co-expression module identification"

### Additional file 1: Further sensitivity analyses of SpaGMD

This additional file presents further sensitivity analyses of SpaGMD and supplementary results from the real-data applications. We investigated the sensitivity of SpaGMD to the spatial covariance bandwidth, which determines the scale of spatial dependence incorporated into the decomposition, as well as to the numbers of spatial locations and genes and the proportion of true spatially variable genes (SVGs). These analyses examined the effects of varying simulation settings on reconstruction accuracy, SVG detection, and spatial gene-module recovery.

We also provide additional results from the mouse olfactory bulb and human breast cancer applications, including SVG detection, agreement among detection methods, and spatial gene-module visualizations. The simulation parameter settings are summarized below.

Table S1: Simulation scenarios and parameter variations. The baseline configuration is $n = 500$, $p = 150$, $h_{\text{noise}} = 0.50$, SVG fraction $\rho = 0.60$, spatial signal scale $= 1.00$, nonspatial signal scale $= 1.50$, and noise covariance scale $= 0.50$ and the nonspatial rank is 5

| No. | Scenario | Varied parameter | Setting |
| ---: | --- | --- | --- |
| 1 | Baseline | None | Baseline settings |
| 2 | Sample size | Spatial locations ($n$) | 100 |
| 3 | Sample size | Spatial locations ($n$) | 1000 |
| 4 | Gene number | Genes ($p$) | 500 |
| 5 | Bandwidth | $h_{\text{noise}}$ | 0.20 |
| 6 | Bandwidth | $h_{\text{noise}}$ | 0.80 |
| 7 | SVG prevalence | SVG fraction ($\rho$) | 0.10 |
| 8 | SVG prevalence | SVG fraction ($\rho$) | 0.20 |
| 9 | SVG prevalence | SVG fraction ($\rho$) | 0.50 |
| 10 | SVG prevalence | SVG fraction ($\rho$) | 0.80 |
| 11 | Spatial signal | Spatial scale | 0.30 |
| 12 | Spatial signal | Spatial scale | 0.60 |
| 13 | Spatial signal | Spatial scale | 1.60 |
| 14 | Noise / SNR | Noise covariance scale | 0.25 |
| 15 | Noise / SNR | Noise covariance scale | 1.00 |
| 16 | Nonspatial signal | Nonspatial scale | 0.50 |
| 17 | Nonspatial signal | Nonspatial scale | 3.00 |
| **Total unique configurations** | | | **17** |

#### 1 Sensitivity to spatial bandwidth selection

We considered three true noise bandwidths ($h_{\text{noise}} = 0.2$, 0.5, and 0.8) and compared SpaGMD reconstructions using the true bandwidth, the median pairwise spatial distance, and the 80th percentile of pairwise spatial distances. The true rank was retained throughout (Supplementary

Fig. S1).Across all three noise bandwidth settings, SpaGMD consistently reduced empirical type-I error relative to the observed matrix for all four SVG detection methods (Supplementary Fig. S1A). The magnitude of the reduction depended on the true spatial correlation range, with larger reductions generally observed when the true noise bandwidth was smaller. Importantly, the three bandwidth-selection strategies produced broadly similar results within each setting, suggesting that SpaGMD's ability to reduce false-positive SVG detection was relatively robust to the bandwidth choices considered.Changes in SVG detection power were also generally small across bandwidth-selection strategies (Supplementary Fig. S1B). Spatial gene-module recovery remained consistently high across bandwidth-selection strategies, with ARI, NMI, and purity values close to their upper bounds for both MERINGUE and Giotto (Supplementary Fig. S1C).

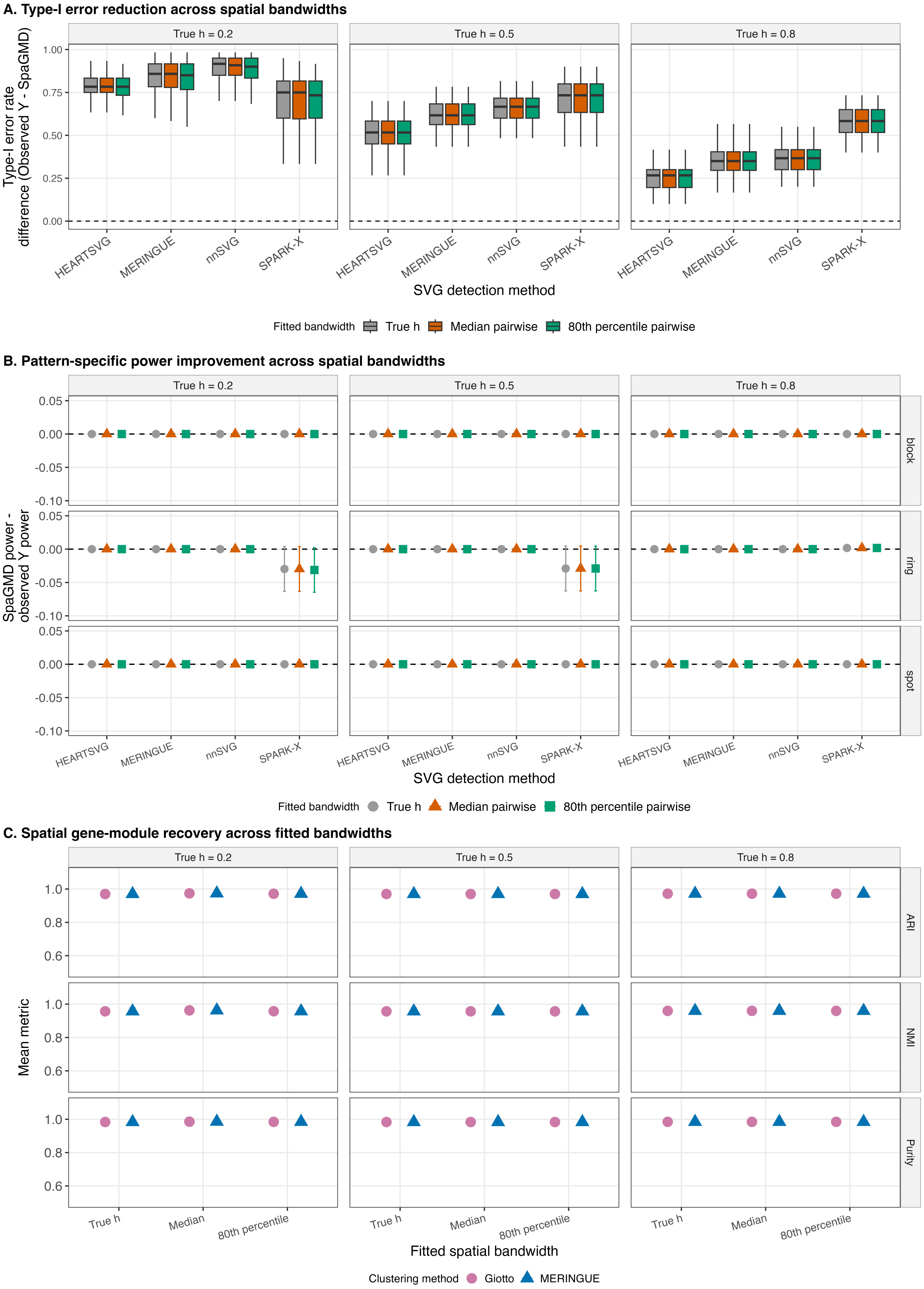

A. Type-I error reduction across spatial bandwidths
True h = 0.2
True h = 0.5
True h = 0.8
Type-I error rate difference (Observed Y - SpaGMD)
1.00
0.75
0.50
0.25
0.00
HEARTSVG
MERINGUE
nnSVG
SPARK-X
HEARTSVG
MERINGUE
nnSVG
SPARK-X
HEARTSVG
MERINGUE
nnSVG
SPARK-X
SVG detection method
Fitted bandwidth
True h
Median pairwise
80th percentile pairwise
B. Pattern-specific power improvement across spatial bandwidths
True h = 0.2
True h = 0.5
True h = 0.8
SpaGMD power - observed Y power
0.05
0.00
-0.05
-0.10
block
0.05
0.00
-0.05
-0.10
ring
0.05
0.00
-0.05
-0.10
spot
HEARTSVG
MERINGUE
nnSVG
SPARK-X
HEARTSVG
MERINGUE
nnSVG
SPARK-X
HEARTSVG
MERINGUE
nnSVG
SPARK-X
SVG detection method
Fitted bandwidth
True h
Median pairwise
80th percentile pairwise
C. Spatial gene-module recovery across fitted bandwidths
True h = 0.2
True h = 0.5
True h = 0.8
Mean metric
1.0
0.8
0.6
ARI
1.0
0.8
0.6
NMI
1.0
0.8
0.6
Purity
True h
Median
80th percentile
True h
Median
80th percentile
True h
Median
80th percentile
Fitted spatial bandwidth
Clustering method
Giotto
MERINGUE

Figure S1: **Sensitivity of SpaGMD to the spatial bandwidth.** SpaGMD was used with true bandwidth, the median pairwise distance, or the 80th percentile of pairwise distances, with the true rank, for three true noise bandwidths. **(A)** Type-I error reduction relative to the observed matrix. **(B)** Differences in pattern-specific power. **(C)** Spatial gene-module recovery (ARI, NMI, and purity) for MERINGUE and Giotto.

#### 2 Sensitivity to dataset dimensions

To assess how the performance of SpaGMD varies with number of spatial locations and genes, we independently varied each while holding the remaining simulation parameters fixed as baseline scenario(Supplementary Fig. S2). SpaGMD consistently achieved substantially lower relative Frobenius reconstruction error than both the observed matrix and conventional PCA (Supplementary Fig. S2A). Increasing the number of genes was associated with a further reduction in SpaGMD reconstruction error, whereas reconstruction performance remained relatively stable across the examined numbers of spatial locations. SpaGMD reduced empirical type-I error relative to the observed matrix and PCA across the evaluated numbers of genes and spatial locations (Supplementary Fig. S2B). The magnitude of this reduction generally increased with the number of spatial locations, although the extent of improvement varied slightly among SVG detection methods. Changes in detection power were comparatively small for most methods and spatial patterns. (Supplementary Fig. S2C). SpaGMD also generally improved ARI and NMI relative to the observed expression matrix across both MERINGUE and Giotto, although the magnitude and variability of the improvements depended on the number of genes, spatial locations, and retained rank(Supplementary Fig. S2D).

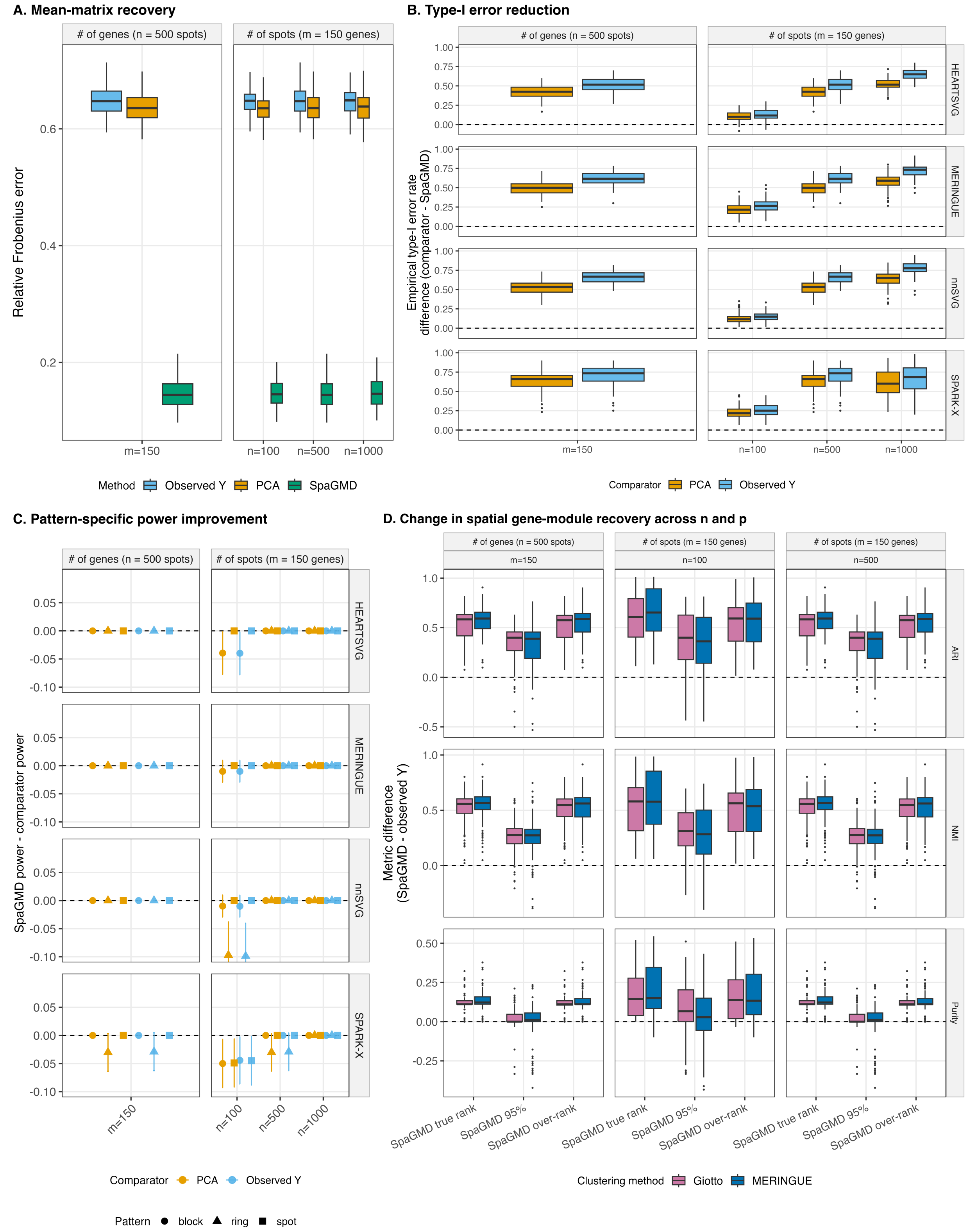



Figure S2: **Sensitivity of SpaGMD to the numbers of spatial locations and genes.** **(A)** Relative Frobenius reconstruction error for the observed matrix, PCA, and SpaGMD. **(B)** Type-I error reduction. **(C)** Differences in pattern-specific power. **(D)** Changes in spatial gene-module recovery (ARI and NMI) for MERINGUE and Giotto.

### 3 Sensitivity to the proportion of true SVGs

We further examined whether SpaGMD performance depended on the proportion of spatially variable genes in the simulated expression matrix. The fraction of true SVGs was varied from 10% to 80%, while all remaining simulation parameters were held at their baseline values. SpaGMD reconstructions used the true spatial bandwidth and true rank (Supplementary Fig. S3).

Across all evaluated SVG proportions, SpaGMD consistently reduced empirical type-I error relative to the observed expression matrix and PCA (Supplementary Fig. S3A). The magnitude of the reduction remained relatively stable for most SVG detection methods, although greater variation was observed for SPARK-X at higher SVG fractions.Pattern-specific SVG detection power was largely preserved across SVG fractions for HEARTSVG, MERINGUE, and nnSVG (Supplementary Fig. S3B). In contrast, SPARK-X exhibited very slight reductions in power for some spatial patterns, particularly ring patterns, with the magnitude of the reduction varying across SVG proportions. Spatial gene-module recovery generally improved as the proportion of true SVGs increased (Supplementary Fig. S3C).

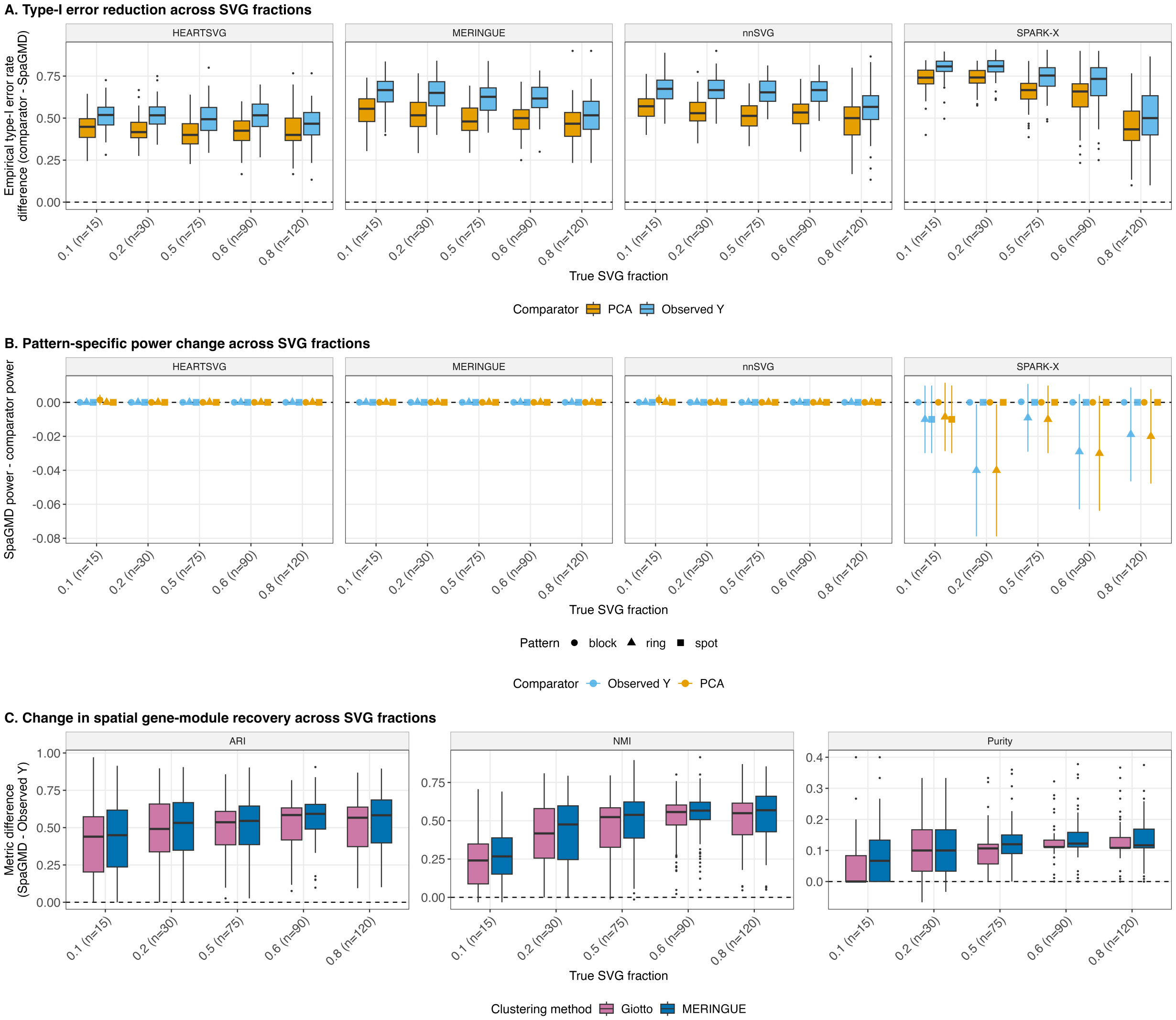


Figure S3: **Sensitivity of SpaGMD to the proportion of true SVGs.** The proportion of true SVGs varied from 10% to 80%, with the true bandwidth and true rank. **(A)** Type-I error reduction relative to the observed matrix and PCA. **(B)** Differences in pattern-specific power. **(C)** Spatial gene-module recovery.

### 4 Real World Data Applications

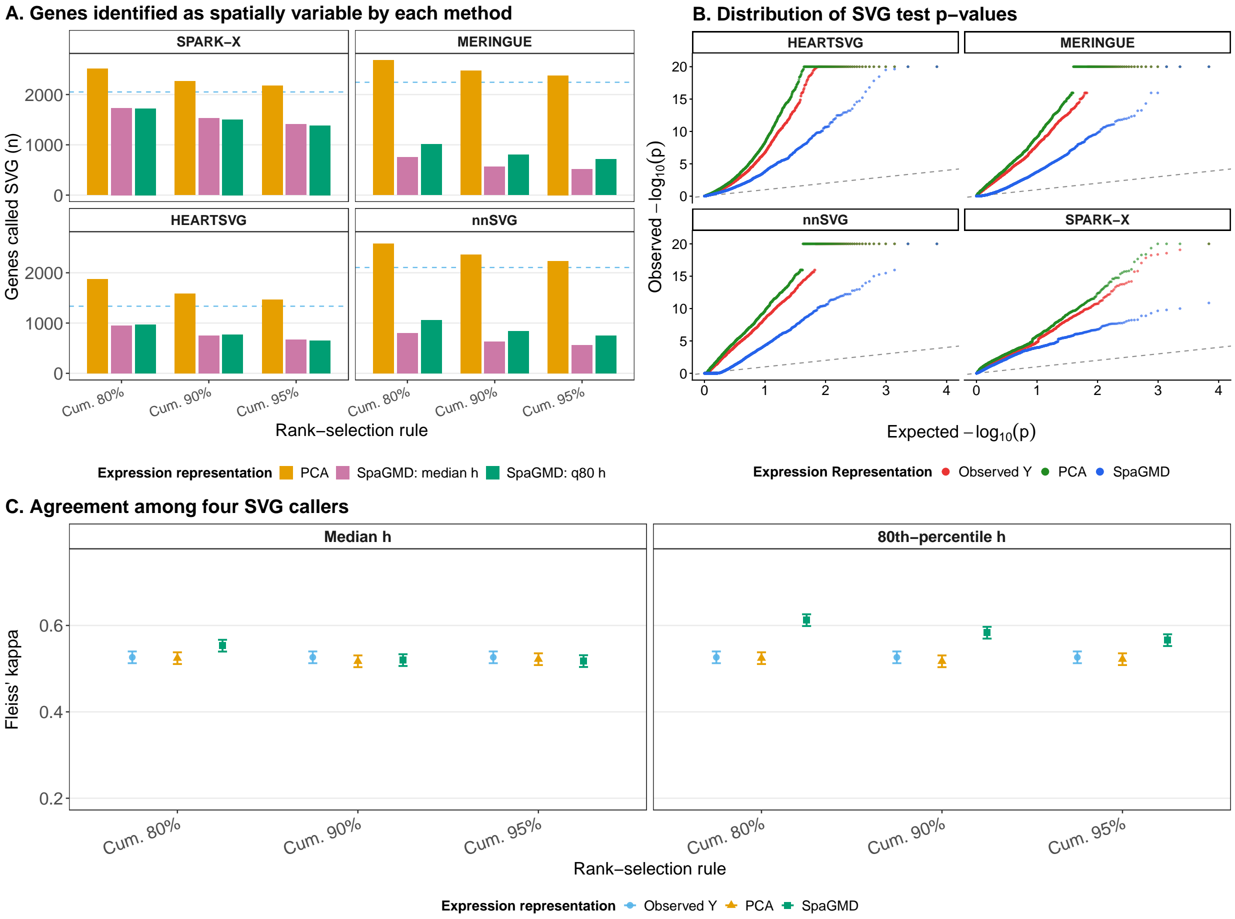



Figure S4: **Effects of SpaGMD reconstruction on SVG detection and spatial gene-module identification in human breast cancer tissue.** **(A)** Number of spatially variable genes (SVGs) identified by SPARK-X, MERINGUE, HEARTSVG, and nnSVG using the observed normalized expression matrix ($Y$), PCA, and SpaGMD reconstructions across cumulative variance thresholds of 80%, 90%, and 95%. SpaGMD was evaluated using both the median and 80th-percentile spatial bandwidths. Dashed horizontal lines indicate the SVG counts obtained from $Y$ as a reference. **(B)** Quantile–quantile (Q-Q) plots comparing the observed distributions of raw SVG-test $p$ values with the theoretical uniform-null expectation for $Y$, PCA, and SpaGMD. PCA and SpaGMD reconstructions correspond to the 90% cumulative variance threshold, with SpaGMD evaluated at the 80th-percentile bandwidth. The dashed diagonal lines represent the null expectation. Observed $-\log_{10}(p)$ values were capped at 20 for visualization. **(C)** Agreement among the four SVG detection methods, quantified using Fleiss' kappa, across expression representations, bandwidths, and rank-selection thresholds. Points indicate kappa estimates, and error bars represent 95% confidence intervals.

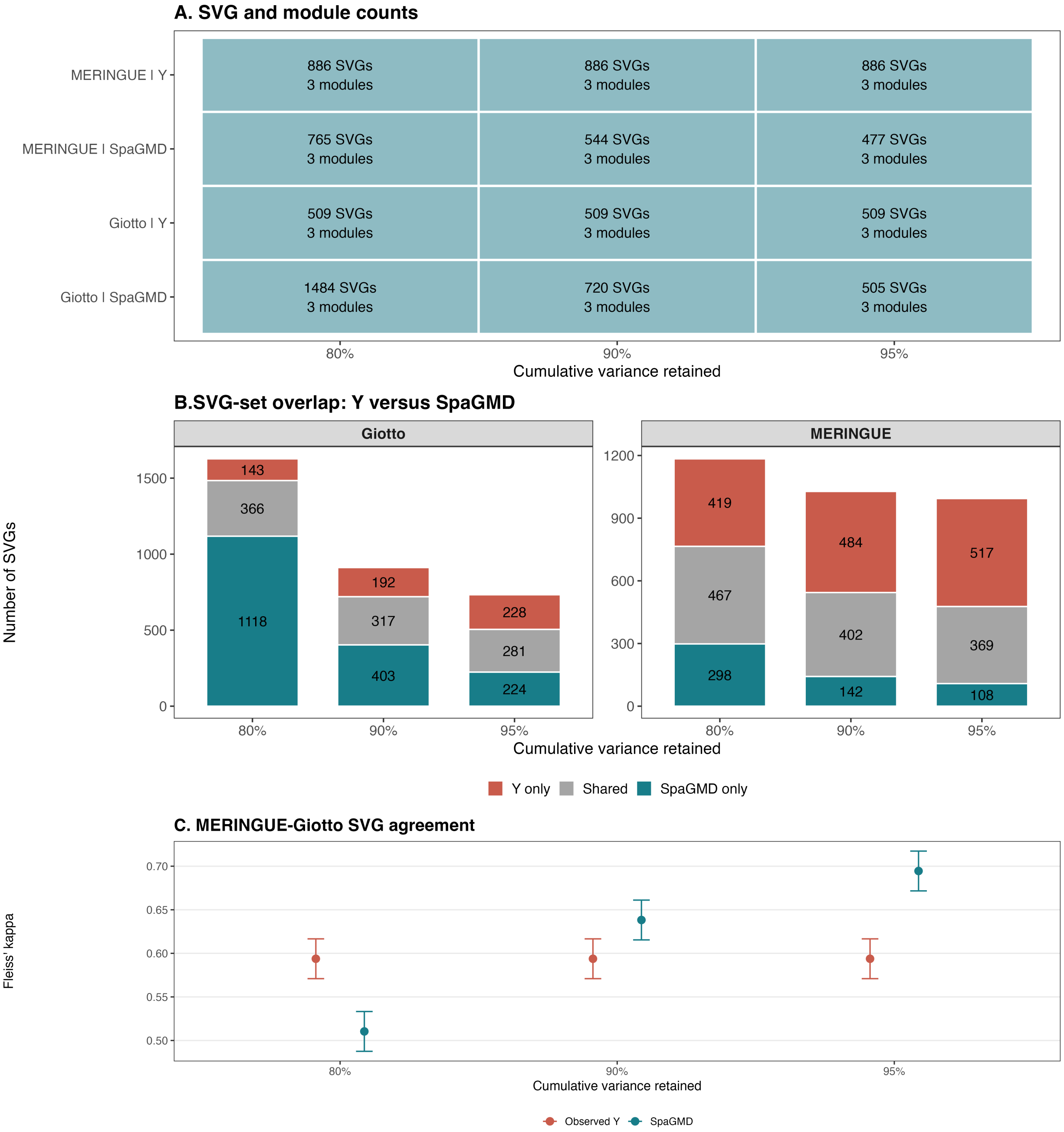


Figure S5: **Sensitivity of spatially variable gene detection and inter-method agreement to SpaGMD rank selection in the mouse olfactory bulb.** **(A)** Number of spatially variable genes (SVGs) identified by MERINGUE and Giotto using the observed normalized expression matrix ($Y$) and SpaGMD-reconstructed expression across cumulative variance thresholds of 80%, 90%, and 95%. The number of detected gene modules is also reported for each clustering solution. **(B)** Overlap of SVG sets identified from $Y$ and SpaGMD-reconstructed expression, evaluated separately for MERINGUE and Giotto at each cumulative variance threshold. Stacked bars indicate genes identified exclusively from $Y$, shared between the two representations, or identified exclusively from SpaGMD. **(C)** Agreement between MERINGUE and Giotto SVG assignments, quantified using Fleiss' kappa for $Y$ and SpaGMD across the three cumulative variance thresholds. Points represent kappa estimates, and error bars indicate 95% confidence intervals. The $Y$ results are repeated across thresholds as a fixed reference because the observed expression matrix does not depend on SpaGMD rank selection. All SpaGMD reconstructions used the 80th-percentile spatial bandwidth.

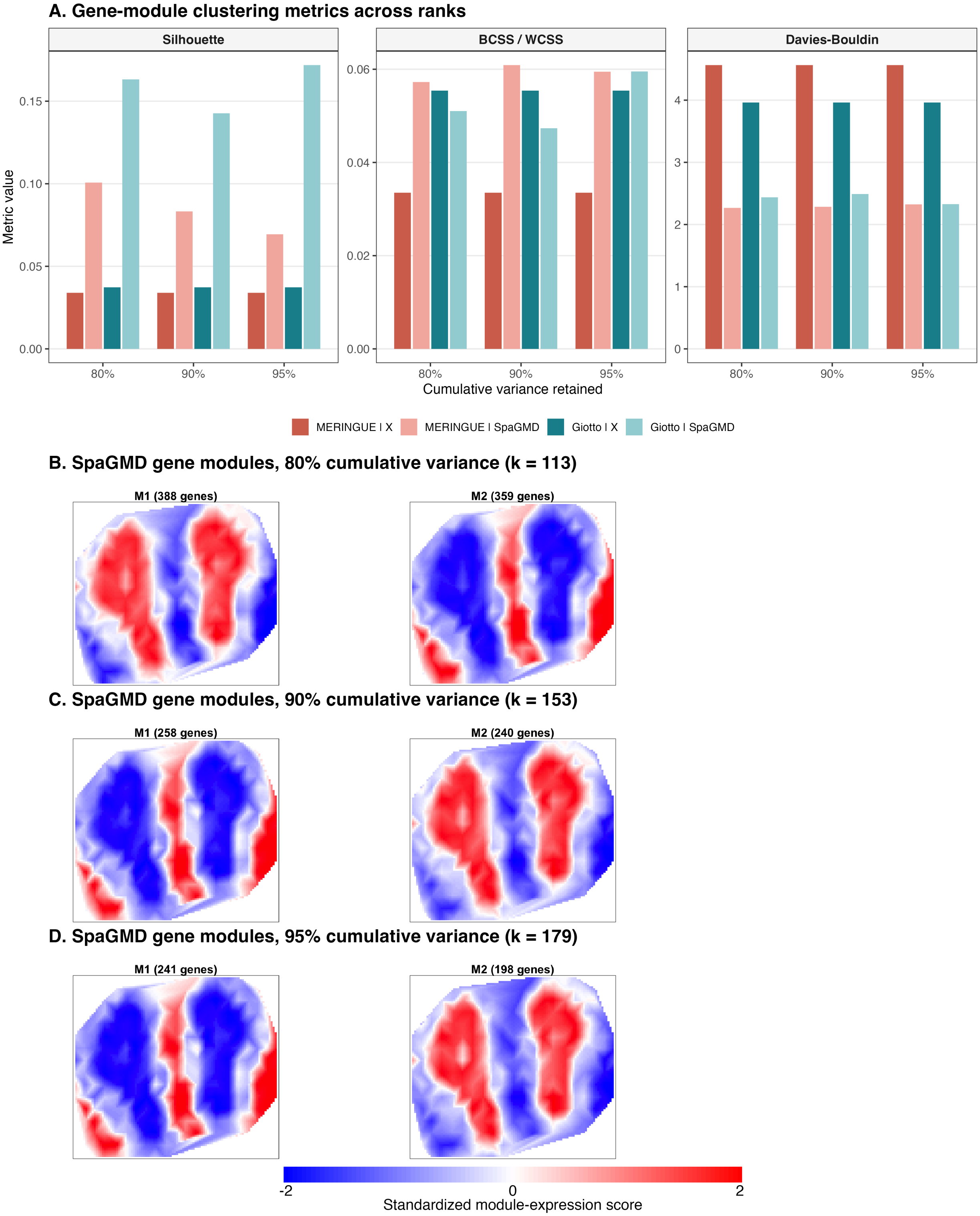

A. Gene-module clustering metrics across ranks
Silhouette
BCSS / WCSS
Davies-Bouldin
Metric value
0.00
0.05
0.10
0.15
0.00
0.02
0.04
0.06
0
1
2
3
4
80%
90%
95%
80%
90%
95%
80%
90%
95%
Cumulative variance retained
MERINGUE | X
MERINGUE | SpaGMD
Giotto | X
Giotto | SpaGMD
B. SpaGMD gene modules, 80% cumulative variance (k = 113)
M1 (388 genes)
M2 (359 genes)
C. SpaGMD gene modules, 90% cumulative variance (k = 153)
M1 (258 genes)
M2 (240 genes)
D. SpaGMD gene modules, 95% cumulative variance (k = 179)
M1 (241 genes)
M2 (198 genes)
-2
0
2
Standardized module-expression score

Figure S6: **Internal clustering metrics of gene modules and spatial expression patterns following SpaGMD reconstruction in the mouse olfactory bulb with median bandwidth.** **(A)** Comparison of three gene-module clustering metrics (silhouette coefficient, between-cluster to within-cluster sum-of-squares ratio [BCSS/WCSS], and Davies-Bouldin index) for MERINGUE and Giotto applied to the observed normalized expression matrix ($Y$) and SpaGMD-reconstructed expression matrix across cumulative variance thresholds of 80%, 90%, and 95%. Higher silhouette coefficients and BCSS/WCSS ratios and lower Davies-Bouldin indices indicate more favorable clustering characteristics. Each clustering solution was evaluated in its corresponding expression space ($Y$ or SpaGMD reconstruction). Bars for $Y$ are identical across thresholds because the observed matrix does not depend on the SpaGMD rank; they are repeated as a reference. **(B–D)** Spatial expression patterns of the two gene modules identified by MERINGUE using SpaGMD-reconstructed expression at cumulative variance thresholds of **(B)** 80%, **(C)** 90%, and **(D)** 95%, corresponding to reconstruction ranks of 113, 153, and 179, respectively. Modules were identified with the tree cut used in all main analyses (`deepSplit` = 0); Fig. S7 shows the same analysis with a finer cut. For each module, spatial scores were calculated by averaging gene-wise standardized expression across module genes and subsequently standardizing the resulting scores across spatial locations. Blue indicates lower relative module expression, white indicates approximately average expression, and red indicates higher relative expression. Scores are displayed on a common color scale from $-2$ to 2. All SpaGMD reconstructions used the median spatial bandwidth.

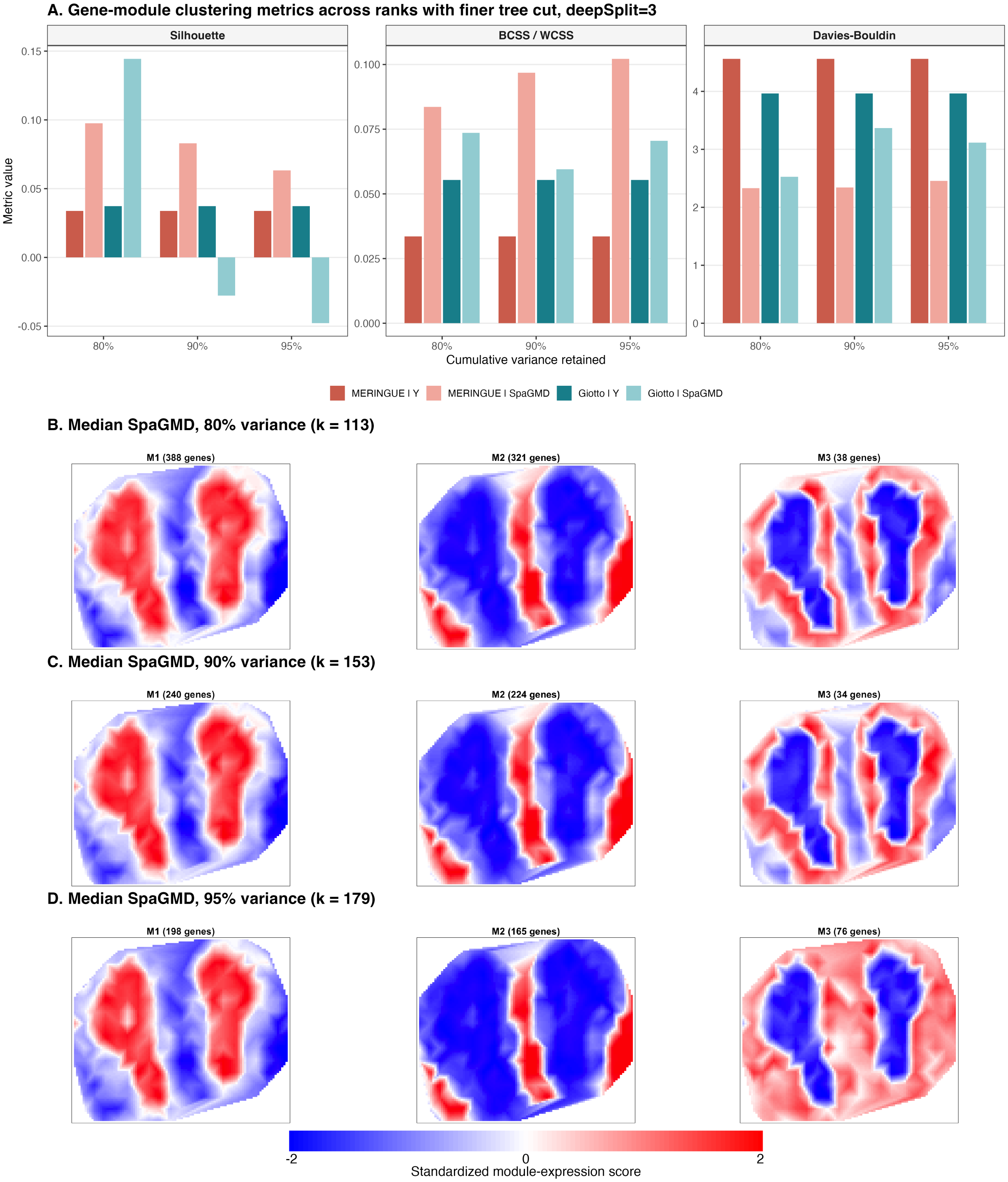

A. Gene-module clustering metrics across ranks with finer tree cut, deepSplit=3
Silhouette
BCSS / WCSS
Davies-Bouldin
Metric value
0.15
0.10
0.05
0.00
-0.05
0.100
0.075
0.050
0.025
0.000
4
3
2
1
0
80% 90% 95%
80% 90% 95%
80% 90% 95%
Cumulative variance retained
MERINGUE | Y
MERINGUE | SpaGMD
Giotto | Y
Giotto | SpaGMD
B. Median SpaGMD, 80% variance (k = 113)
M1 (388 genes)
M2 (321 genes)
M3 (38 genes)
C. Median SpaGMD, 90% variance (k = 153)
M1 (240 genes)
M2 (224 genes)
M3 (34 genes)
D. Median SpaGMD, 95% variance (k = 179)
M1 (198 genes)
M2 (165 genes)
M3 (76 genes)
-2
0
2
Standardized module-expression score

Figure S7: **Gene modules in the mouse olfactory bulb with the median bandwidth and a finer tree cut.** Same analysis as Fig. S6, but with MERINGUE's dynamic tree cut at `deepSplit` $= 3$ instead of 0. **(A)** Internal clustering metrics (silhouette coefficient, BCSS/WCSS, and Davies-Bouldin index) for MERINGUE and Giotto applied to $Y$ and to the SpaGMD reconstruction; the number of Giotto modules was set to the number found by MERINGUE. **(B-D)** Spatial expression patterns of the three gene modules identified by MERINGUE from the SpaGMD reconstruction at cumulative variance thresholds of **(B)** 80%, **(C)** 90%, and **(D)** 95% (ranks 113, 153, and 179). With this cut, a third module separates at every threshold; its pattern surrounds the inner regions, as does the third module under the 80th-percentile bandwidth (Fig. 5), with which it shares 33 of 38 genes at 80% and 26 of 34 at 90%. All SpaGMD reconstructions used the median spatial bandwidth.

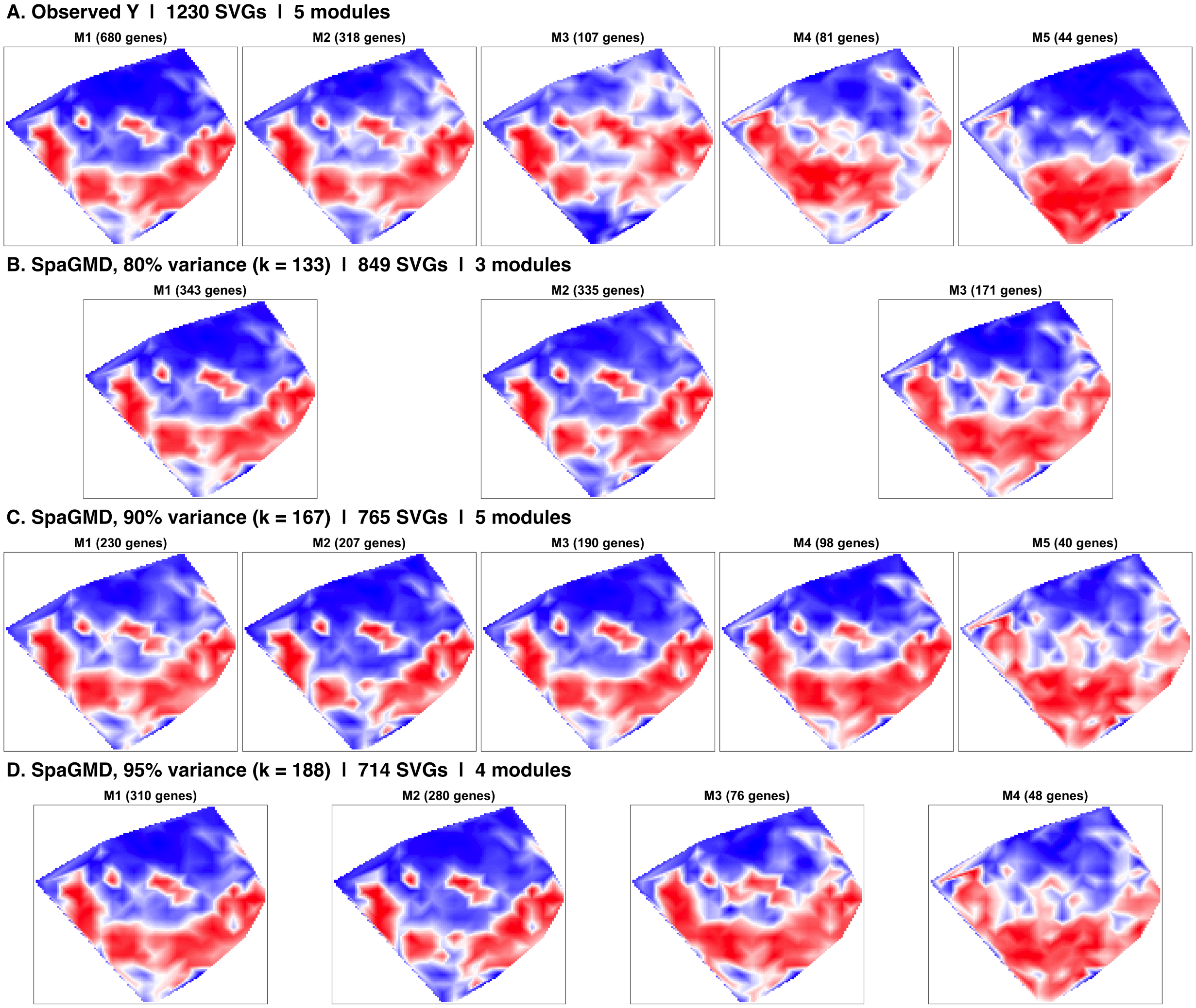


Figure S8: **Spatial expression patterns of MERINGUE gene modules in human breast cancer tissue.** **(A)** Five gene modules identified from 1,230 SVGs using the observed normalized expression matrix ($Y$). **(B-D)** Gene modules identified using SpaGMD-reconstructed expression at cumulative variance thresholds of **(B)** 80% ($k = 133$; 849 SVGs; three modules), **(C)** 90% ($k = 167$; 765 SVGs; five modules), and **(D)** 95% ($k = 188$; 714 SVGs; four modules). SVGs were identified and clustered separately within each expression representation. For each module, spatial scores were calculated by averaging gene-wise standardized expression across module genes and subsequently standardizing the resulting scores across spatial locations. Blue indicates lower relative module expression, white indicates approximately average expression, and red indicates higher relative expression. Module labels indicate the number of genes in each module. All SpaGMD reconstructions used the 80th-percentile spatial bandwidth.
